# Skin microbiomes in Neotropical lizards reflect local habitat yet are distinct from the environment

**DOI:** 10.64898/2026.12.14.773970

**Authors:** M. E. Donohue, S. R. Garnsey, F. H. Hilmi, A. M. Martin, R. R. Rojas Zamora, J. B. Talavera, L. C. Cook, L. Swierk

## Abstract

Skin-associated microbial communities can affect vertebrate health, but the ecological and evolutionary factors structuring the skin microbiota of several vertebrate taxa are poorly understood. We used 16S rRNA sequencing of skin swabs from seven Neotropical lizard species from Costa Rica and Peru to compare cutaneous microbial communities with those of lizard microhabitats. First, we asked whether skin microbiomes differed from those in the environment. Then, we tested a hypothesis of phylosymbiosis. Finally, we leveraged expanded sampling of one species, *Anolis aquaticus*, to elucidate fine-scale ecological effects of site, habitat type (primary vs. mixed secondary forests), and geographic distance. Skin and environmental samples differed in microbial composition but not alpha diversity. Sampling site explained more variation in microbial community composition than did whether the microbial community was sampled from a lizard or its microhabitat. We found no significant phylogenetic signal in alpha diversity and only nominal beta diversity signal, which did not remain significant after correcting for multiple testing. In *A. aquaticus*, both site and habitat type were associated with microbial community composition, while geographic distance, sex, body mass, and snout-vent length were unrelated to skin microbial communities. We also detected significant differences in the abundance of lizard skin microbiome taxa, predicted pathways, and Kegg orthologs between habitat types. Together, our findings suggest that host ecology powerfully shapes Neotropical lizard skin microbiomes, highlighting the potential vulnerability of lizard health in the face of environmental change.

## Introduction

The skin is a critical barrier between animals and their external environments (Chuong et al., 2002; Proksch et al., 2008). Vertebrate animal skin hosts diverse microbial communities that can be symbiotic and may have adaptive functions (Fontaine and Kohl, 2023; Michalska-Madej et al., 2026; Woodhams et al., 2023). However, current knowledge of vertebrate skin microbiota is heavily biased toward humans, other mammals, and amphibians (reviewed by Ross et al., 2019). While this focus has conceptually deepened understanding of the many roles of skin microbiota, including host-microbiome-pathogen interactions (Byrd et al., 2018; Chen et al., 2018), the skin microbiota of many vertebrate groups remain largely unexplored (Ross et al., 2019). In ectothermic vertebrates, there is good evidence that skin-associated microorganisms play major roles in immune defense and pathogen resistance (e.g., Harris et al., 2009; Lowrey et al., 2015; Loyau et al., 2024; Sun et al., 2023; Varga et al., 2019). In some amphibians, skin microbiota inhibit pathogens such as chytrid (*Batrachochytrium dendrobatidis* (*Bd*) and *B. salamandrivorans*), and therapeutic treatments have even been developed to combat infections in other amphibian species (Trevelline et al., 2019). Further work has found host ecology and evolution to be important factors shaping skin microbiome variation within and between amphibian species (e.g., Ramírez-Barahona et al., 2023; Zanovello et al., 2024).

Compared to amphibians, the origins and functions of skin microbiomes in reptiles are poorly understood, despite their potential importance in light of reptiles’ globally threatened status (Cox et al., 2022; Gibbons et al., 2000) and the occurrence of serious emerging reptile skin diseases (Haydt and Neuman-Lee, 2026; Paré and Sigler, 2016; Schilliger et al., 2023; Watson et al., 2015). Work in this area does indicate that reptile skin hosts diverse and possibly stable microbiomes (e.g., Weitzman et al., 2018). There is also evidence that reptile skin microbial communities could provide adaptive benefits to their reptilian hosts: skin microbiota in some snakes can inhibit the fungal pathogen *Ophidiomyces ophiodiicola* (e.g., Hill et al., 2018) . However, the intrinsic and extrinsic drivers of reptile skin microbial communities are unclear (Hoffbeck and Taylor, 2026). A recent study highlights that host species, site, and season explain little of the variation in gecko skin microbial communities (Weitzman et al., 2025). The few studies on reptiles, in addition to broader context from other ectothermic vertebrates, suggest that reptile skin bacterial communities may originate from both host-associated and environmental sources.

Anthropogenic habitat alteration and fragmentation can likewise change skin microbial communities in ectotherms, and conservation biologists have argued that these microbial alterations should be counted among the major threats to wildlife (Jiménez et al., 2020; Neely et al., 2023; Trevelline et al., 2019). Human environmental disturbance can result in dysbiosis of amphibian skin microbiomes that weaken adaptive responses to *Bd* (e.g., Bernardo-Cravo et al., 2020). Identifying natural variation in skin microbiomes has enabled researchers to evaluate disease risk and microbiome-based treatments (e.g., Williams et al., 2019). In reptiles, similar information is largely unavailable, though identifying if reptile skin microbiome changes are associated with human disturbance would be a precursor to identifying if there is a corresponding impact on host health. Such work is particularly timely as recent syntheses have emphasized the need to expand lizard microbiome research across taxa and to move from descriptive surveys toward studies that test microbial function and ecological consequences (Williams et al., 2026).

Lizards are an especially useful group for investigating the associations and potential functions of reptilian skin microbiota. Among reptiles, lizards have especially high species richness (> 7,000 recognized species) and extreme variation in morphology, ecology, and microhabitats (Meiri, 2024; Uetz et al., 2026). Despite this diversity, lizard skin microbiomes remain understudied, and a recent review highlights the need to better understand all types of host-microbiome relationships in lizards (Williams et al., 2026). Although research on reptilian skin microbiomes is slowly growing, this expansion is particularly centered on the relationships of microbial communities and disease (particularly ophidiomycosis) in snakes (Haydt and Neuman-Lee, 2026). Lizards provide an opportunity to study how hosts and environments are associated with skin microbial communities in an ecologically diverse group of vertebrates.

Here, we characterize skin microbial communities of seven lizard species sampled across three field sites in Costa Rica and Peru and compare these communities with those collected from lizard microhabitats. We tested whether lizard skin communities differed in composition and alpha diversity from lizard microhabitats. Second, we tested a hypothesis of phylosymbiosis (i.e., phylogenetic signal of the skin microbiome) in alpha and beta diversity. Last, using a more extensively sampled semiaquatic anole, *Anolis aquaticus*, we examined if site, history of human habitat disturbance, geographic distance, and host characteristics (sex, body mass, and snout-vent length) were associated with skin microbial community structure and diversity. We use both cross-species comparisons and a more focused within-species analysis to investigate how host ecology, evolutionary history, and history of habitat disturbance are associated with reptile skin bacterial communities.

## Methods

### Field sampling

We sampled lizard skin microbiota from lizards at two sites in Puntarenas Province, Costa Rica and in Loreto, Maynas Province, Peru between 2022 and 2024. Costa Rican sites included Las Cruces (LC) Biological Station in Coto Brus (8°47’09”N, 82°57’32”W), a premontane wet forest, and Osa Conservation (OC) Campus (8°24’13”N, 83°20’12”W) in Puerto Jiménez, a mixture of Pacific lowland tropical wet forest and premontane wet forests on ridges. At both Costa Rican sites (LC and OC), lizards were sampled at the sides of streams and small rivers in valleys on mountain slopes. In Peru, lizards were sampled in the lowland upper Amazon Basin at the Amazon Conservatory for Tropical Studies (3°15’05”S, 72°54’27”W) in the Napo-Sucusari Biological Reserve (NSBR) in Loreto, Maynas Province. Peruvian lizards were sampled in the forest understory and forest edges along trails and also from the ACTS Canopy Walkway, a 0.5 km aerial platform-and-bridge system that permits access to canopy-level sampling up to 36 m above the forest floor.

We sampled lizards during their active hours (0800 to 1730h) by slowly walking through typical habitat along stream edges and forest trails or on the canopy walkway. Once found, most lizards were captured using a lasso (a slipknot on the end of a fishing pole). One canopy species (*Uracentron flaviceps*) was captured using non-toxic glue boards (Zani and Vitt, 1995) (21.6 ×13.3 cm, L × W; Catchmaster, Bayonne, NJ, USA), which we attached to canopy-height branches and monitored continuously until lizard capture; lizards were removed from traps with vegetable oil.

Upon capture, a lizard was kept on the lasso’s slipknot and rested on a flat surface, and one finger was gently placed against the lizard’s pelvic girdle to keep the lizard in place. For lizards captured on glue boards, swabbing occurred before release from glue boards, which required human handling. Following Weitzman et al. (2018), we used a sterile swab to sweep the lizard’s anterior dorsum and top and sides of its head. Swabs were passed over each region of the lizard (dorsum and head) ca. 10 times in total. We ensured that the swab did not touch surfaces other than the lizard’s head and dorsum. At each site (LC, OC, and NSBR), we additionally collected individual environmental samples of the specific microhabitats where lizards were found, collected at the same time and place of lizard sampling. These environmental samples included lizard perches and possible lizard perches within 1 m of the capture site, but not surfaces that were in physical contact with the lizard during our observations. In the case of semi-aquatic species, some additional swabs (n = 5) were touched to perches that were wet with stream water. Each swab was then swirled in its own individual vial of DNA/RNA Shield (Zymo, R1100). Vials were sealed and stored at room temperature or at -20°C for less than 3 weeks and then transported to Binghamton University where they were stored at -80 °C until sample processing. Prior to release, we recorded lizard sex, snout-vent length (SVL) to the nearest millimeter using a ruler, and mass to the nearest 0.1 g using a spring scale. We marked each lizard with non-toxic nail polish at the base of its tail to avoid resampling during the study period.

### DNA extraction and preparation for sequencing

Samples were vortexed for 60 seconds to remove adherent bacteria and then centrifuged to pellet bacterial cells. DNA was extracted from the resulting pellets using the Qiagen DNeasy Blood and Tissue kit (69504) per manufacturer’s instructions including the modified protocol for pretreatment for Gram Positive bacteria. Briefly, pellets were resuspended in 180 µL of enzymatic lysis buffer (20 mM Tris-Cl pH 8, 2 mM EDTA, 1.2 % v/v Triton X-100 and 20 mg/mL lysozyme added immediately before use). Samples were incubated for 30 minutes at 37 °C prior to proteinase K treatment. Samples were then taken through the purification of total DNA from animal tissues spin column protocol from Qiagen. Following column elution, an additional ethanol precipitation of the DNA was undertaken to increase the overall concentration and further purify the DNA. DNA concentrations were measured on a Nanodrop One. Final purified DNA was resuspended in water and stored at -80 °C until sequencing. One set of samples was sent to Microbiome Insights (Richmond, British Columbia) and another set of samples was sent to Zymo Research (Irvine, California) for 16S sequencing. All samples were prepared for 16S sequencing using primer sets against the conserved V1-V3 region and sequenced on an Illumina MiSeq (Microbiome Insights) or Illumina NextSeq 2000 (Zymo).

### Bioinformatics and data analysis

Raw sequences were processed using QIIME2 (Bolyen et al., 2019). Forward reads were quality-filtered, denoised, and screened for chimeras using DADA2 (Callahan et al., 2016), yielding 7,210,472 reads across 89 samples (range: 35-286,921 reads/sample; mean: 81,017). Taxonomy was assigned using the QIIME2 sklearn classifier trained on the SILVA132 reference database (Quast et al., 2012). We then removed amplicon sequence variants (ASVs) that had fewer than 10 total reads, were found in fewer than two samples, and/or were not classified as prokaryotic. The resulting dataset comprised 5,471,842 reads across 79 samples (mean: 67,554 reads/sample). To differentiate host-specific and environmental microbes, lizard samples underwent additional filtering via removal of ASVs detected in environmental samples. For all analyses except differential abundance, we compared results before and after filtering environmental ASVs.

We divided the samples into three datasets: (1) the full dataset, which includes all lizard and environmental samples, (2) lizard samples only, and (3) *Anolis aquaticus* from Las Cruces only. For downstream analyses, we built a rooted microbial tree using the QIIME2 “align-to-tree-mafft-fasttree” pipeline based on representative sequences. We then calculated alpha and beta diversity separately for each dataset using the QIIME2 “diversity core-metrics-phylogenetic” command with rarefaction values customized to maximize sample retention. QIIME2 artifacts were imported to R using qiime2R (Bisanz, 2018) for data analysis and visualization. We used Benjamini-Hochberg corrections for all subsequent statistical tests.

To characterize general patterns of microbial composition in the full dataset, we used ggplot2 (Wickham, 2016) to create a stacked barplot displaying each sample’s five most abundant bacterial phyla, with all remaining phyla collapsed into “other” (Fig. 1). To evaluate statistical differences in bacterial composition, we used ANCOM-BC (Lin and Peddada, 2020) . We analyzed beta diversity across four standard metrics (Bray-Curtis, Jaccard, unweighted UniFrac, and weighted UniFrac) in three steps per dataset: (1) visual assessment of clustering patterns on Principal Coordinates Analysis (PCoA) plots, (2) PERMANOVAs using the adonis2 function in vegan (Oksanen et al., 2025) 9,999 permutations, and (3) homogeneity of variance using vegan’s betadisper function with 9,999 permutations. We analyzed alpha diversity across four standard metrics (observed ASVs, Shannon index, Faith’s phylogenetic distance, and Pielou’s evenness) using Kruskal-Wallis tests for categorical variables and Spearman’s correlation for continuous variables. Alpha diversity was visualized using ggplot2 boxplots.

**Figure 1.**
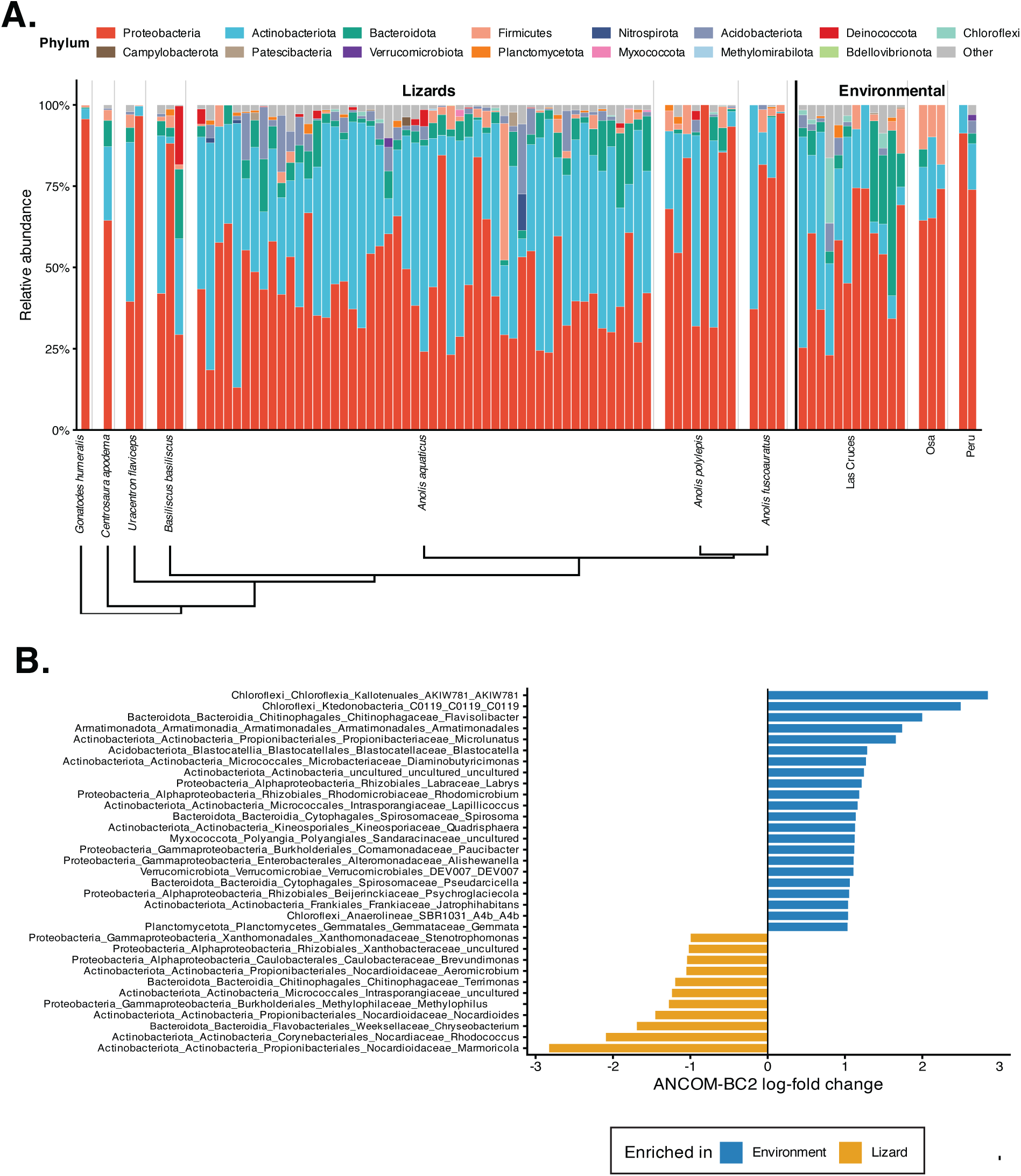
Microbiome composition across lizard skin and environmental samples. **A) Top 5 most abundant phyla per sample across host species and sampling locations.** Stacked bar plots denote the relative abundance of bacterial phyla identified in lizard skin and environmental samples. Each bar represents a single sample, with colors corresponding to bacterial phyla and relative abundances summing to 100%. Low-abundance phyla are grouped as “Other.” Proteobacteria and Actinobacteriota dominate most lizard skin bacterial communities, although their relative abundances vary considerably among individuals and host species. B) Differential abundance of bacterial taxa between lizard skin and environmental samples with Analysis of Compositions of Microbiomes with Bias Correction 2 (ANCOM-BC2) at the genus level. Bars represent estimated log-fold changes in taxon abundance, with positive values (orange) indicating enrichment in environmental samples and negative values (blue) indicating enrichment in lizard skin samples. Taxa are labeled using their full taxonomic classifications, from domain to genus or the lowest available taxonomic resolution. A total of 31 taxa exhibited significant differential abundance following Benjamini–Hochberg false discovery rate correction (FDR-adjusted *P* < 0.05).

To evaluate phylogenetic signal of skin microbiome diversity, we used the dataset that included all lizard samples and no environmental samples. We constructed a lizard phylogenetic tree and accompanying newick file using timetree.org. To collapse each microbiome dataset such that the number of samples matched the number of tips on the lizard phylogenetic tree, we used the mean-ceiling approach to generate a single representative skin microbiome for each host species. We calculated multivariate Blomberg’s K for beta diversity using the K.mult function with 9,999 permutations in the R package phylocurve (Goolsby, 2016). For alpha diversity, we calculated univariate measures of Blomberg’s K using the phylosig function in phytools with 9,999 permutations (Revell, 2024).

For the dataset including just *A. aquaticus* from Las Cruces, we performed additional analyses to further elucidate ecological effects on the skin microbiome within a single well-sampled population. We predicted skin microbiome function using the picrust2 pipeline (Douglas et al., 2020) and used MaAsLin2 (Mallick et al., 2021) to evaluate differences in functional pathways and KEGG orthologs across habitat types. Finally, we used Mantel tests with 9,999 permutations to evaluate the relationship between geographic distance and beta diversity.

## Results

### Field sampling

After filtering, a total of 61 lizards were used in this study (Table 1). We sampled the following lizard species: *Anolis aquaticus, Anolis fuscoauratus, Anolis polylepis, Basiliscus basiliscus*, *Centrosaura apodema, Gonatodes humeralis,* and *Uracentron flaviceps.* All lizards captured were adult or subadult individuals, with the exception of *Basiliscus basiliscus,* all of which were juveniles. One species, *A. aquaticus*, was sampled within three habitat types at Las Cruces: primary forest (n = 12), mixed secondary forest (n = 23), and regenerating abandoned pasture (n = 1); sites differed in land use history, but were otherwise similar in physical characteristics (tree- and boulder-lined streams of less than 3 m in width and 1.5 m in depth, with steep banks, rock walls, and small islands of vegetation). Species or sites represented without replication are included in the results qualitatively and for visualization purposes but excluded from statistical tests where appropriate.

**Table 1.** Number of swabs of lizard skin and microhabitat collected at three field sites in Costa Rica and Peru ultimately retained for analysis. LC = Las Cruces Biological Station, Costa Rica; OC = Osa Conservation, Costa Rica; NSBR = Napo-Sucusari Biological Reserve, Peru. Environmental samples were collected from likely lizard perches and other nearby microhabitat surfaces. Numbers indicate the final counts included in the study following filtering. Dashes indicate that the species’ geographic range does not extend to the given site.

| ***Sample*** | **LC** | **OC** | **NSBR** | **Total** |
|---|---|---|---|---|
| *Anolis aquaticus* | 36 | 5 | - | 41 |
| *Anolis fuscoauratus* | - | - | 4 | 4 |
| *Anolis polylepis* | 3 | 5 | - | 8 |
| *Basiliscus basiliscus* | 3 | 0 | - | 3 |
| *Centrosaura apodema* | 1 | 0 | - | 1 |
| *Gonatodes humeralis* | - | - | 2 | 2 |
| *Uracentron flaviceps* | - | - | 2 | 2 |
| Microhabitat samples | 12 | 3 | 3 | 18 |

### Differentiation of lizard skin and environmental microbiomes

Sequencing depth and filtering statistics for all datasets are summarized in Table 2. Across the full dataset, microbiomes were dominated by Proteobacteria (52.4%) and Actinobacteriota (33.5%). Other abundant phyla included Bacteroidota (5.6%), Firmicutes (2.6%), and Acidobacteriota (2.4%) (Fig. 1a). ANCOM-BC2 identified 31 bacterial taxa that differed significantly between lizard skin and environmental microbial communities (FDR < 0.05). Of these, 22 taxa were enriched in environmental samples, while 9 were enriched in lizard skin samples. Environmental communities were enriched in taxa belonging to several bacterial phyla, including Chloroflexi, Bacteroidota, Actinobacteriota, Proteobacteria, and Verrucomicrobiota. In contrast, lizard skin communities were primarily enriched in Actinobacteriota and Proteobacteria, particularly members of the genera *Marmoricola*, *Rhodococcus*, *Nocardioides*, *Aeromicrobium*, *Methylophilus*, and *Cupriavidus*. The largest differences in abundance were observed for Chloroflexi-associated taxa in environmental samples and *Marmoricola* in lizard skin samples (Fig. 1b).

**Table 2.** Summary of sequencing depth and filtering across 16S rRNA metabarcoding datasets. The full dataset was quality-filtered, screened for chimeras, and restricted to prokaryotic sequences. Subsequent datasets were generated by retaining lizard samples, *Anolis aquaticus* samples, or *A. aquaticus* samples collected at Las Cruces (LC). Filtered datasets additionally excluded amplicon sequence variants (ASVs) detected in environmental samples. For each dataset, the table reports the number of samples, total sequence reads, and minimum, maximum, and mean reads per sample.

| ***Dataset*** | ***Filtering*** | ***Sample count*** | ***Total features*** | ***Min / sample*** | ***Max / sample*** | ***Mean*** |
|---|---|---|---|---|---|---|
| **Full** | Chimeras, quality, only prokaryotes retained | 79 | 5,471,842 | 35 | 253,883 | 67,554 |
| **Lizard (unfiltered)** | Full + environmental samples removed | 61 | 4,093,681 | 4,529 | 253,883 | 64,979 |
| **Lizard (filtered)** | Full + environmental samples removed + environmental ASVs removed | 61 | 1,123,972 | 158 | 82,717 | 17,840 |
| ***A. aquaticus*** **(unfiltered)** | Full + only *Anolis aquaticus* samples retained | 41 | 1,977,502 | 4,529 | 187,813 | 45,988 |
| ***A. aquaticus*** **(filtered)** | Full + only *Anolis aquaticus* samples retained + environmental ASVs removed | 39 | 763,330 | 2,099 | 82,717 | 18,618 |
| **LC** ***A. aquaticus*** **(unfiltered)** | Full + only *Anolis aquaticus* samples for LC retained | 36 | 1,238,992 | 4,529 | 154,598 | 34,416 |
| **LC** ***A. aquaticus*** **(filtered)** | Full + only *Anolis aquaticus* samples for LC retained + environmental ASVs removed | 36 | 433,402 | 2,099 | 35,250 | 12,039 |

Principal coordinates analysis (PCoA) further revealed variation in bacterial community composition among lizard species and environmental samples across all four beta-diversity metrics (Fig. 2a-d). PERMANOVA identified significant effects of both sample type (lizard vs. environment) and sampling site on bacterial community composition across all metrics (FDR < 0.05). However, sampling site explained substantially more variation than sample type, accounting for approximately 14.6% of variation in Bray-Curtis dissimilarity, 7.5% in Jaccard dissimilarity, 15.2% in unweighted UniFrac, and 19.8% in weighted UniFrac. In contrast, sample type explained only 2.0–5.6% of variation across metrics (Fig. 2e-h).

**Figure 2.**
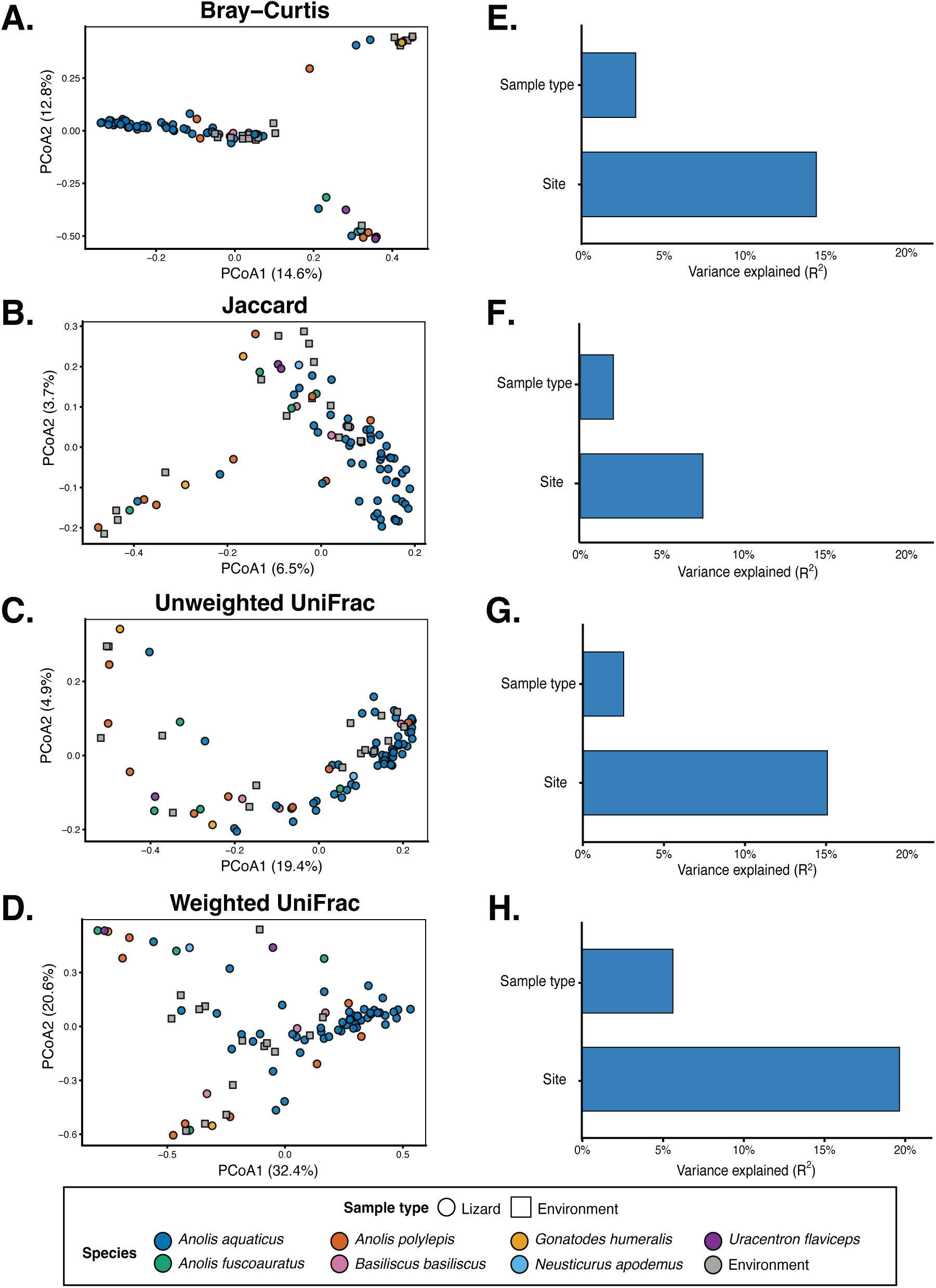
Beta diversity of lizard skin and environmental microbiomes. **A–D) Principal coordinates analysis (PCoA) of four beta diversity metrics.** Each point represents an individual microbiome sample, with circles indicating lizard skin samples and squares indicating environmental samples. Lizard samples are colored by host species, while environmental samples are shown in gray. **E–H) Effects of sample type and sampling site on microbiome beta diversity for each metric.** Each barplot corresponds to the PCoA to its left (e.g., panels A and E show Bray-Curtis beta diversity). Bar plots show PERMANOVA results of variation (R²) explained by sample type (lizard skin versus environment) and sampling site. Sampling site explained more variation than sample type across all four metrics. All associations were statistically significant following Benjamini-Hochberg correction (FDR < 0.05).

Alpha diversity did not differ significantly between lizard skin and environmental microbial communities across any of the four metrics examined (Wilcoxon rank-sum tests, all P > 0.05). However, lizard skin microbiomes exhibited slightly higher median observed ASV richness (278 vs. 263), Shannon diversity (5.70 vs. 4.72), and Pielou’s evenness (0.732 vs. 0.609) (Fig. 3a). In contrast, sampling site significantly influenced all alpha diversity metrics (Kruskal-Wallis tests, FDR < 0.001). Significant differences among the sites were detected for Faith’s phylogenetic diversity (H = 34.3, adjusted P < 0.001), observed ASV richness (H = 33.4, adjusted P < 0.001), Pielou’s evenness (H = 23.6, adjusted P < 0.001), and Shannon diversity (H = 35.5, adjusted P < 0.001).

**Figure 3.**
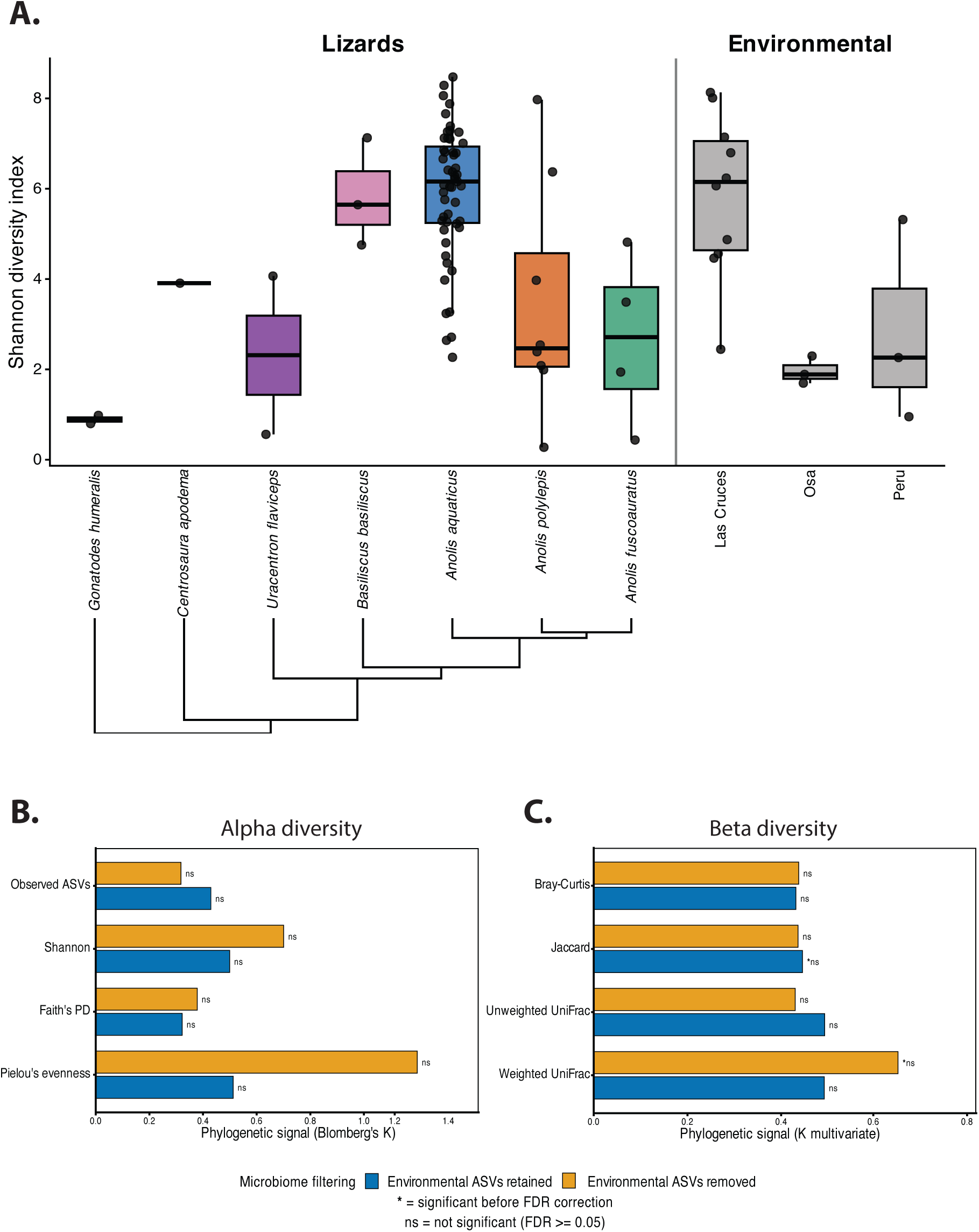
No evidence of phylosymbiosis in lizard skin microbiomes. **A) Shannon alpha diversity of lizard skin and environmental bacterial communities.** Each point represents an individual microbiome sample. Boxplots indicate the median, interquartile range (IQR), and whiskers extending to the most extreme values within 1.5 × IQR. Shannon diversity accounts for both taxonomic richness and evenness, with higher values indicating greater bacterial diversity. **B–C) Comparison of phylogenetic signal in lizard skin microbiome diversity before and after removal of environmental ASVs.** Bars represent observed Blomberg’s K values. Statistical significance was assessed using 9,999 random permutations, followed by Benjamini–Hochberg false discovery rate (FDR). **B)** No alpha-diversity metric exhibited significant phylogenetic signal before or after FDR correction (ns = not significant; FDR ≥ 0.05). Removal of environmental ASVs increased Blomberg’s K for Shannon diversity, Faith’s PD, and Pielou’s evenness, while decreasing K for observed ASVs. The largest increase occurred in Pielou’s evenness (K = 0.512 to 1.199). **C)** Although phylogenetic signal was nominally significant for unfiltered Jaccard dissimilarity and filtered weighted UniFrac, neither remained significant following FDR correction.

### No evidence of phylosymbiosis in lizard skin microbiomes

Phylogenetic signal was not detected in any alpha diversity metric, regardless of whether environmentally associated bacterial taxa were filtered or retained in lizard samples (all FDR > 0.05; Fig. 3b). When environmental taxa were removed, Blomberg’s K ranged from 0.318 for observed ASV richness to 1.199 for Pielou’s evenness. Retaining environmental taxa resulted in more consistent K values across metrics (0.322–0.512), with the largest change observed for Pielou’s evenness (K = 1.199 vs. 0.512).

Multivariate phylogenetic signal analyses (Kmult) revealed limited evidence that host evolutionary relationships structure lizard skin microbiome composition, with results varying according to whether environmentally associated bacterial taxa were retained or removed. When environmental taxa were retained, Jaccard dissimilarity exhibited nominally significant phylogenetic signal (K = 0.445, P = 0.0278), whereas Bray-Curtis and UniFrac metrics were not significant. In contrast, removing environmental taxa eliminated the Jaccard signal but produced nominally significant phylogenetic signal for weighted UniFrac (K = 0.649, P = 0.026). However, neither association remained significant after correcting for multiple comparisons (FDR > 0.05) (Fig. 3c).

### Host ecology shapes the Anolis aquaticus skin microbiome

PCoA demonstrated variation in *A. aquaticus* skin microbiome composition across sampling sites, both before and after removing environmentally associated ASVs (Figs. 4a-d; S1). PERMANOVA identified sampling site as the strongest predictor of bacterial community composition, explaining approximately 19-31% of variation across beta-diversity metrics. Site significantly influenced Bray-Curtis, Jaccard, and weighted UniFrac dissimilarities (FDR < 0.05), whereas its association with unweighted UniFrac was not significant. Habitat type (primary vs. mixed secondary) explained approximately 7-13% of variation across Bray-Curtis, Jaccard, and weighted UniFrac metrics. In contrast, host sex, body mass, and snout–vent length were not significant predictors of microbiome composition (Figs. 4e-h). Removing environmental ASVs did not alter the overall patterns of association between ecological variables and microbiome composition. Sampling site remained the strongest predictor, followed by habitat, with nearly identical proportions of variance explained and statistical significance across all four metrics (Fig. S2).

**Figure 4.**
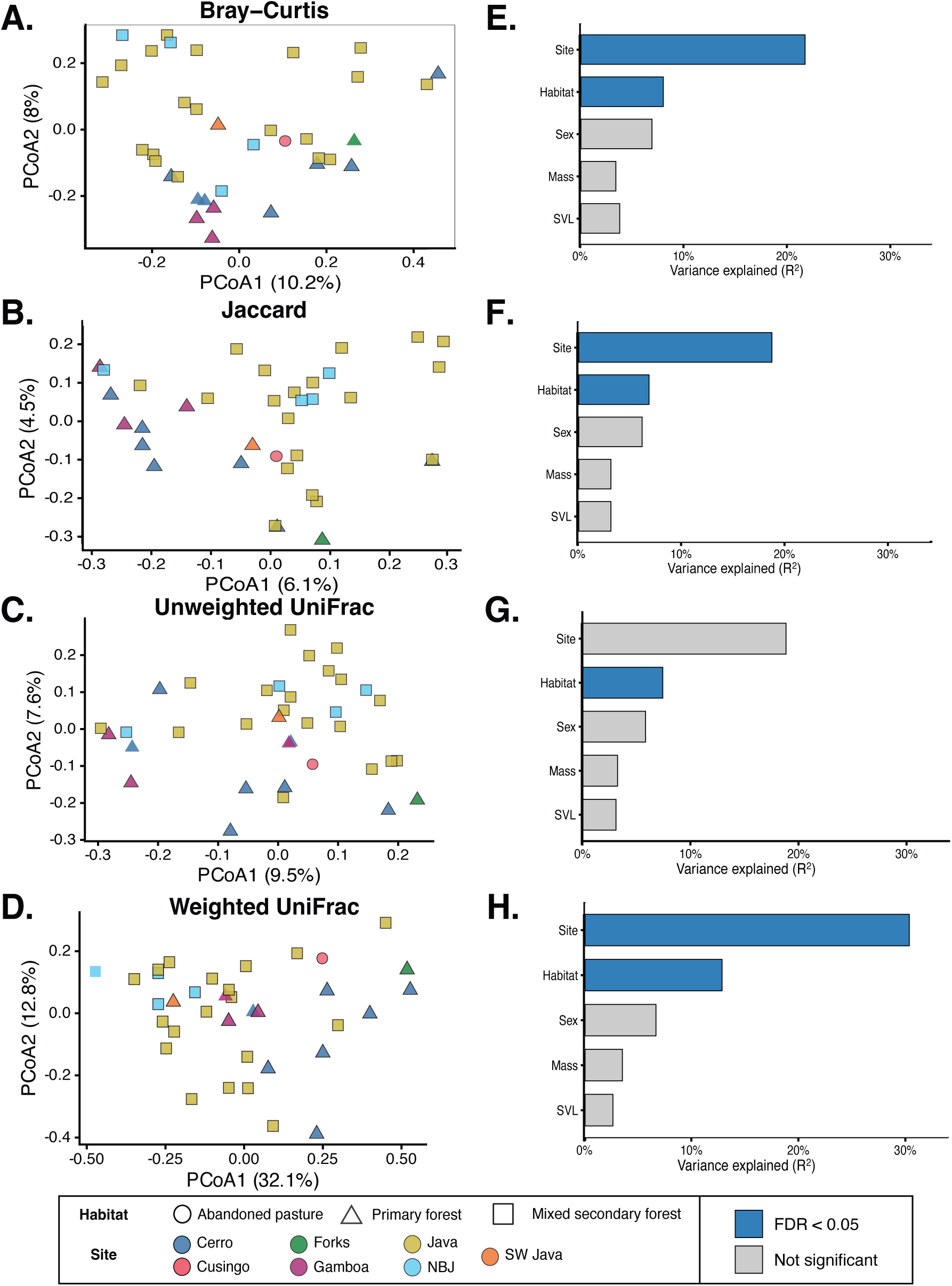
Beta diversity of *Anolis aquaticus* skin microbiomes across host variables after removing environmental ASVs. **A–D) Principal coordinates analysis (PCoA) of four beta diversity metrics.** Each point represents an individual microbiome sample, with shapes indicating habitat type and colors indicating sampling sites. **E–H) Effects of ecological and physiological variables on microbiome beta diversity for each metric.** Each barplot corresponds to the PCoA to its left (e.g., panels A and E show Bray-Curtis beta diversity). Bar plots show PERMANOVA results of variation (R²) explained by sampling site, habitat type, sex, body mass, and snout-vent length (SVL). After Benjamini-Hochberg correction, habitat was significant for all four metrics, and sampling site was significant for three (FDR < 0.05). Sex, mass, and SVL were not significant before or after Benjamini-Hochberg correction. The abandoned pasture sample was retained in visualizations but excluded from statistical comparisons due to insufficient replication.

Alpha diversity varied across sampling sites and habitat types in *A. aquaticus*, with differences particularly evident in bacterial richness and phylogenetic diversity (Figs. 5, S3-S7). Before environmental ASV removal, observed ASV richness was significantly higher in mixed secondary forest than in primary forest (Wilcoxon W = 54.5, P = 0.00392, FDR = 0.0157). Faith’s phylogenetic diversity was also higher in mixed secondary forest, although this difference was not significant after multiple-testing correction (FDR = 0.0841). Following environmental ASV removal, observed ASV richness remained higher in mixed secondary forest (W = 66.5, P = 0.0136), but the association no longer met the significance threshold after FDR correction (FDR = 0.0544). No significant habitat-associated differences were detected in Shannon diversity or Pielou’s evenness under either filtering approach. Similarly, no pairwise differences among sampling sites remained significant after FDR correction, regardless of environmental ASV filtering. Analyses of host and ecological predictors also revealed no significant associations between alpha diversity and sampling site, habitat type, sex, body mass, or snout-vent length after multiple-testing correction (Figs. S6, S7).

**Figure 5.**
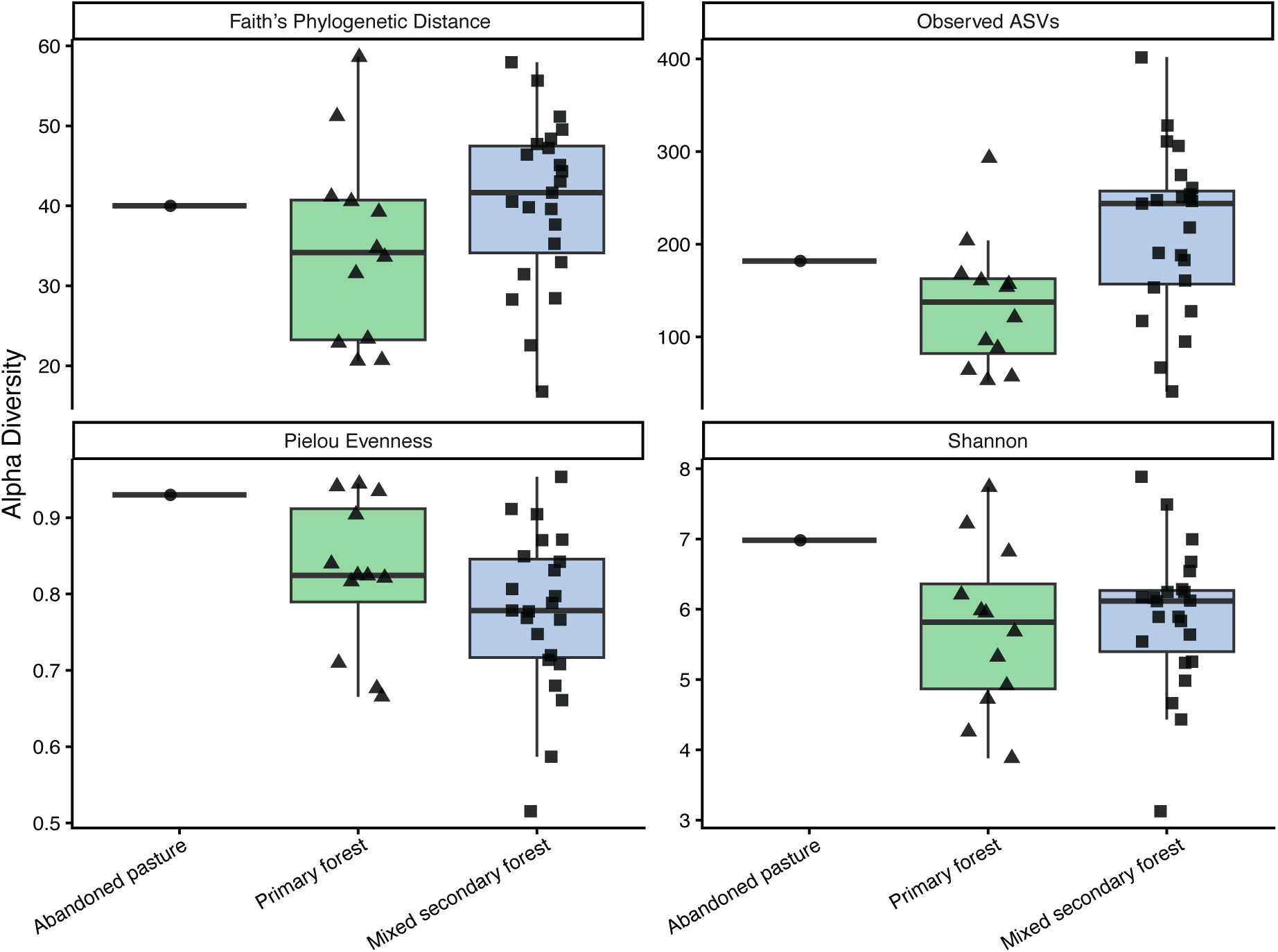
Alpha diversity of *Anolis aquaticus* skin microbiomes across habitat types after filtering environmental ASVs. Points represent individual samples, with shapes indicating habitat type. Boxes represent the interquartile range, horizontal lines indicate medians, and whiskers extend to 1.5 times the interquartile range. Wilcoxon rank-sum tests showed Observed ASV richness was higher in mixed secondary forest than in primary forest (W = 66.5, p = 0.0136), although this difference was not significant after Benjamini–Hochberg correction (FDR = 0.0544). No significant differences were detected in Faith PD, Pielou’s evenness, or Shannon diversity before or after Benjamini–Hochberg correction. The abandoned pasture sample was retained in visualizations but excluded from statistical comparisons due to insufficient replication.

Geographic distance was not significantly associated with *A. aquaticus* skin microbiome dissimilarity, regardless of whether environmental ASVs were retained or removed (Figs. S8, S9). Before filtering, Mantel tests revealed weak positive correlations across all four beta-diversity metrics (Mantel r = 0.064-0.126), none of which were statistically significant after multiple-testing correction (FDR = 0.256). Following environmental ASV removal, correlations remained weak or negligible (Mantel r = -0.001 to 0.119; FDR = 0.357-0.483). The greatest change was observed for unweighted UniFrac, which shifted from a weak positive correlation (r = 0.064) to virtually no correlation (r = -0.001). In contrast, weighted UniFrac exhibited a slightly stronger positive correlation after filtering (r = 0.119 vs. 0.087).

Differential abundance analyses showed that habitat type was significantly associated with the taxonomic composition and predicted functional potential of *A. aquaticus* skin microbiomes (Fig. 6). ANCOM-BC2 identified 27 differentially abundant bacterial taxa, of which 20 were enriched in primary forests and seven in mixed secondary forests (Fig. 6a). Taxa exhibiting the strongest enrichment in primary forests included *Aurantisolimonas*, *Pseudolabrys*, and RB41, whereas members of Saccharimonadales, *Methylobacterium*-*Methylorubrum*, and PLTA13 exhibited the strongest enrichment in mixed secondary forests. MaAsLin2 identified 14 differentially abundant metabolic pathways, with 11 enriched in mixed secondary forests and three enriched in primary forests (Fig. 6b). Microbiomes from lizards in mixed secondary forest habitats exhibited greater functional potential for carbohydrate degradation, peptidoglycan biosynthesis, energy metabolism, and purine metabolism, with particularly strong enrichment for galactitol degradation and the superpathway of hexitol degradation. Primary forest microbiomes were enriched in pathways associated with ubiquinol-7 biosynthesis, heme biosynthesis, and peptidoglycan maturation. All nine differentially abundant predicted KEGG Orthologs were enriched in secondary/mixed forests, including genes encoding flavoprotein hydroxylase, resorcinol 4-hydroxylases, and a major inositol transporter (Fig. 6c).

**Figure 6.**
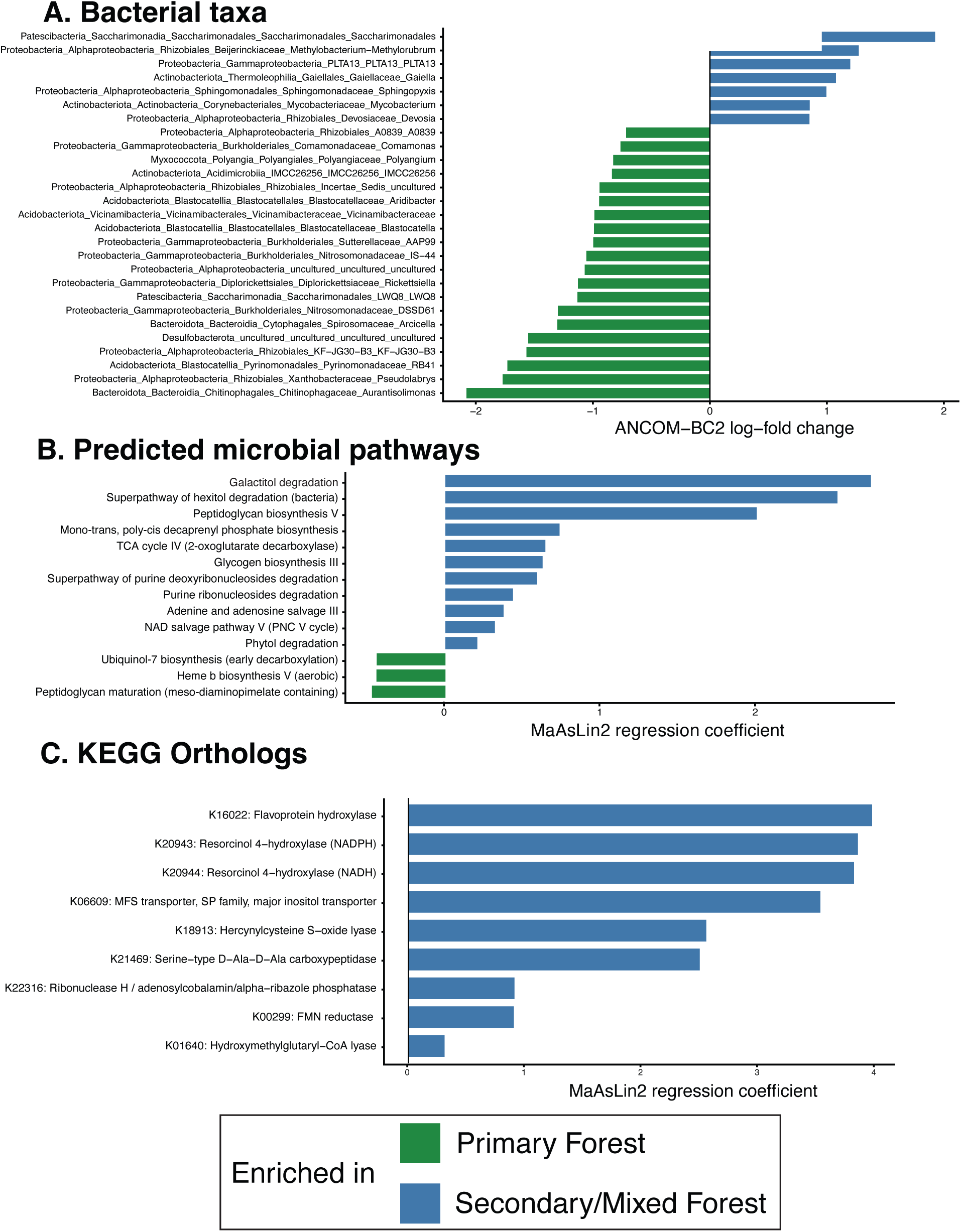
Differential abundance of bacterial taxa and predicted microbial functions between primary and mixed secondary forest habitats in *Anolis aquaticus* at Las Cruces. **(A)** Differentially abundant bacterial taxa identified using ANCOM-BC2, with log-fold changes indicating the magnitude and direction of enrichment. **(B)** Predicted microbial metabolic pathways and **(C)** KEGG Orthologs associated with forest habitat type, identified using MaAsLin2. Green bars indicate taxa or functions enriched in primary forests and blue bars indicate enrichment in mixed secondary forests.

## Discussion

We examined the ecological and evolutionary correlates of skin microbial communities of seven species of Neotropical lizard. Our results suggest that microbial communities on lizard skin are distinct from those sampled from the lizards’ surrounding microhabitats. Skin and environmental microbial communities differed in beta diversity and in the relative abundance of several bacterial taxa, although alpha diversity did not significantly differ. However, neither alpha diversity nor community composition corresponded to host phylogenetic signal across the sampled lizard species. Our local-scale study of *A. aquaticus* suggests that site and habitat type may be associated with skin microbiome variation. Together, these results indicate that lizard skin bacterial communities are distinguishable from sampled environmental assemblages but are also strongly associated with local ecological context and not consistently predicted by host evolutionary relatedness.

### Microbial communities on lizard skin vs. their microhabitat

Lizard skin samples differed from lizard microhabitats in microbial beta diversity, and differential abundance analyses found bacterial taxa whose relative abundances likewise differed between skin and the microhabitat. Several taxa were enriched on lizard skin, particularly Actinobacteriota and Proteobacteria, including *Marmoricola*, *Rhodococcus*, *Nocardioides*, *Aeromicrobium*, *Methylophilus*, and *Cupriavidus*. However, a greater number of taxa were enriched in microhabitat samples. This pattern suggests some degree of host filtering (Mazel et al., 2018), in which skin conditions promote the establishment or retention of certain microbial taxa from the environment (as in Walker et al., 2019). Filtering could possibly arise due to characteristics of reptilian skin chemistry, immune defense, skin surface structure, hydrophobicity, host behavior, or frequent contact with particular substrates (Baeckens et al., 2021; Li et al., 2016; van Hoek, 2014; Watson et al., 2015; Weitzman et al., 2025; Yenmiş and Ayaz, 2023). Although lizard skin microbiomes tended to harbor greater microbial diversity than environmental samples, differences were not statistically significant in the current study.

Skin microbiomes were more strongly associated with site: across the entire dataset, sampling site explained ca. 7.5 to 19.8% of the variation in beta diversity, compared to ca. 2.0 to 5.6% explained by lizard vs. microhabitat. Site also influenced all four alpha diversity metrics. These findings suggest that overall environment strongly influences the microbiota encountered by lizards and that are subsequently found on their skin. This is consistent with studies of amphibian skin communities, in which host habitat, climate, and environmental microbial assemblages contribute to variation in skin microbiota (Ramírez-Barahona et al., 2023; Zanovello et al., 2024), and also studies on snakes showing that skin communities are partially distinct from the surrounding environmental while still varying across geography and seasons (Walker et al., 2019) , though this is equivocal for some other lizards (Weitzman et al., 2025) .

Removing ASVs detected in environmental samples serves as a useful sensitivity analysis to determine whether results are driven by contamination or meaningful symbiotic signal (Donohue et al., 2022). Across analyses, we found that significant associations between skin microbiome variation and ecological predictors were robust to filtering regime. This provides preliminary evidence that environmental ASVs play a minimal role in skin microbiome community assembly. However, we note that ASV filtering cannot necessarily distinguish symbionts from transient ASVs, as taxa that occur on both a perch and a lizard can either be transient or a retained component of the lizard’s microbiome shed onto a perch. Conversely, an ASV not detected in the limited environmental samples is not necessarily a host-specific resident, because it may simply have been missed. We therefore treat the filtered and unfiltered analyses together as complementary. The filtered dataset gives a conservative view of host-associated taxa, while the unfiltered dataset captures the full community, including environmentally shared taxa.

We also note that we sampled the anterior dorsum and top and sides of the head, rather than the lizard’s entire integument. This is important because bacterial communities can differ among body regions within lizards, suggesting that different skin surfaces may provide distinct microbial niches (Michalska-Madej et al., 2026). The present results should therefore be interpreted as describing the sampled body regions only, rather than all potential host variation and additional influences on the skin microbiome.

### Lizard phylogeny and skin microbial communities

We found no evidence that lizard evolutionary relatedness correlated with lizard skin microbial communities. None of the alpha diversity metrics showed significant phylogenetic signal, and the signals detected for most beta diversity metrics did not remain significant after correction for multiple comparisons. These results contrast with work on some amphibians, in which host taxonomy and phylogeny were associated with bacterial community composition, even as habitat and climate were important correlates of alpha diversity (Ramírez-Barahona et al., 2023). This may imply that patterns documented in amphibians may be poorly generalizable to reptiles, due to fundamental differences in skin structure, physiology, ecology, and interactions with microhabitats/substrates.

### Land use history and Anolis aquaticus microbial communities

We examined the effect of site, habitat type (i.e., human land use history: primary forest, mixed secondary, and abandoned pasture), and geographic distance on the skin microbial communities of a single species, *Anolis aquaticus*. A single host species was used here to test the effect of ecology and geography on microbial communities without the confounding variable of host species. In *A. aquaticus*, site was the strongest predictor of beta diversity, explaining ca. 19 to 31% of variation across the measures examined. Habitat type explained ca. 7 to 13% of variation and was associated with community composition in the PERMANOVA analyses. In particular, our results indicate enrichment of *Methylobacterium*-*Methylorubrum*, *Gaiella*, and *Sphingopyxis* in lizard skin surfaces from the mixed secondary forest, and *Comamonas*, *Aridibacter*, and *Pseudolabrys* in the primary forest. Several of these taxa are associated with terrestrial plants (e.g., Grossi et al., 2025), suggesting that environmental microbiota may underlie this variation.

Predicted functional profiles also differed between primary and mixed secondary habitat types. Bacterial communities associated with lizards in mixed secondary forest were enriched in pathways involved in the degradation of several organic compounds, including sugar alcohols and phytol, as well as pathways associated with nucleotide recycling, glycogen biosynthesis, and bacterial cell wall synthesis. Primary forest skin microbial communities were enriched in pathways involved in the biosynthesis of ubiquinol-7 and heme b, both components of bacterial respiration, and peptidoglycan maturation. However, the extent to which these predicted functions are expressed or ecologically consequential remains unknown (Caspi et al., 2020; Douglas et al., 2020). Compared to those from primary forests, lizard skin microbial communities from mixed secondary forests also had higher predicted abundances of KEGG orthologs corresponding to resorcinol 4-hydroxylases, a flavoprotein hydroxylase, and an inositol transporter; resorcinol 4-hydroxylases participate in the transformation of aromatic compounds, flavoprotein hydroxylases in the oxidation of diverse organic substrates, and inositol transporters in the uptake of inositol as a carbon source (Kanehisa et al., 2025). These predicted functions are possibly involved in organic substrate utilization and nutrient acquisition. Although more work is needed to ascribe ecological function, these findings suggest that human land use history could influence the functional characteristics of the lizard skin microbiome.

While habitat type was associated with microbial composition and potential function, alpha diversity of lizard skin microbial communities did not differ between primary and mixed secondary forests. Instead, it is possible that frequent turnover in the skin microbiome replaces some taxa with others without necessarily changing the total richness or evenness of the community (sensu MacArthur and Wilson, 1969).

We also examined whether greater geographic distance was associated with *A. aquaticus* microbiome dissimilarity in a landscape. Mantel correlations were weak and did not remain significant after multiple comparison correction, providing no evidence of a distance-decay relationship. However, the absence of a distance relationship does not contradict the site effect. Site differences may be due, at least in part, to local environmental conditions that are unrelated to straight-line geographic distances. Direct measurements of local microclimate, substrate, vegetation, and environmental microbial communities will help clarify the factors underlying site-associated variation.

## Conclusions

In amphibians, habitat alteration and forest fragmentation have been associated with changes in skin microbiota (Jiménez et al., 2020; Neely et al., 2023). Amphibian skin bacteria can inhibit fungal pathogens, and the effectiveness of microbial inhibition can depend on environmental conditions such as temperature (Robak et al., 2023). If habitat alteration changes local substrates, microclimates, or environmental microbial source pools, it may also change the bacteria that lizards encounter and that are detected on their skin. Reptile studies similarly suggest potential links between skin bacteria and disease: snake-associated bacterial isolates can inhibit *O. ophiodiicola in vitro*, while snake fungal disease is associated with changes in skin bacterial and fungal communities (Hill et al., 2018; Walker et al., 2019). In this study, we identified that microbial communities on lizard skin differ in composition from environmental microbiota, and that fundamental differences exist in the microbial communities on *A. aquaticus* from forests with different human land use histories. If these changes affect lizard performance or disease susceptibility is an open question.

Reptiles are underrepresented in vertebrate skin microbiome research, and recent reviews call for broader taxonomic sampling and field studies (Ross et al., 2019; Williams et al., 2026). By documenting skin bacterial communities across multiple lizard species and sites, and by identifying site and habitat as correlates of the skin microbial community in *A. aquaticus*, our results identify that the ecological context of skin microbial communities in reptiles is a critical area for future study. Data such as those presented here may allow future studies to evaluate whether habitat disturbance, climate, captivity, or disease is associated with microbial changes in reptiles.

## Acknowledgements

We thank M. Valerio and R. Booze for laboratory assistance and C. Light, P. Bucur, R. Quirós Flores, and E. Valderrama for institutional and logistical assistance. All methods were approved by Binghamton University IACUC (#874-22 and 875-22), and all required research permits were obtained (Costa Rica: R-SINAC-PNI-ACLAP-022-2021, R-039-2022-OT-CONAGEBIO, and R-020-2025-OT-CONAGEBIO; Peru: Resolución Gerencial Regional N.° 007-2024-GRL-GGR-GRDFFS, 16-LOR-AUT-IFS-2024-001). The Morpho Institute provided Peruvian travel, accommodations, and logistics for LS. Funding was provided by a Binghamton University Harpur Faculty Research and Subvention Grant (to LCC and LS); a Sigma Xi Grants in Aid of Research (GIAR), a Binghamton University Beagle Graduate Research Grant, and the Harpur College Graduate Investment Initiative (to AMM); and by the National Science Foundation (REU Site #2150229), which supported SRG and FHH.

## References

Baeckens, S., Temmerman, M., Gorb, S.N., Neto, C., Whiting, M.J., Damme, R. Van, 2021. Convergent evolution of skin surface microarchitecture and increased skin hydrophobicity in semi-aquatic anole lizards. Journal of Experimental Biology 225. 10.1242/jeb.242939

Bernardo-Cravo, A.P., Schmeller, D.S., Chatzinotas, A., Vredenburg, V.T., Loyau, A., 2020. Environmental factors and host microbiomes shape host-pathogen dynamics. Trends Parasitol. 36, 616–633. 10.1016/j.pt.2020.04.010

Bisanz, J.E., 2018. qiime2R: Importing QIIME2 artifacts and associated data into R sessions (Version 0.99).

Bolyen, E., Rideout, J.R., … Caporaso, J.G., 2019. Reproducible, interactive, scalable and extensible microbiome data science using QIIME 2. Nat. Biotechnol. 37, 852–857. 10.1038/s41587-019-0209-9

Byrd, A.L., Belkaid, Y., Segre, J.A., 2018. The human skin microbiome. Nat. Rev. Microbiol. 10.1038/nrmicro.2017.157

Callahan, B.J., McMurdie, P.J., Rosen, M.J., Han, A.W., Johnson, A.J.A., Holmes, S.P., 2016. DADA2: High-resolution sample inference from Illumina amplicon data. Nat. Methods 13, 581–3. 10.1038/nmeth.3869

Caspi, R., Billington, R., Keseler, I.M., Kothari, A., Krummenacker, M., Midford, P.E., Ong, W.K., Paley, S., Subhraveti, P., Karp, P.D., 2020. The MetaCyc database of metabolic pathways and enzymes -a 2019 update. Nucleic Acids Res. 48, D445–D453. 10.1093/nar/gkz862

Chen, Y.E., Fischbach, M.A., Belkaid, Y., 2018. Skin microbiota–host interactions. Nature 553, 427–436. 10.1038/nature25177

Chuong, C.M., Nickoloff, B.J., Elias, P.M., Goldsmith, L.A., Macher, E., Maderson, P.A., Sundberg, J.P., Tagami, H., Plonka, P.M., Thestrup-Pederson, K., Bernard, B.A., Schröder, J.M., Dotto, P., Chang, C.M., Williams, M.L., Feingold, K.R., King, L.E., Kligman, A.M., Rees, J.L., Christophers, E., 2002. What is the “true” function of skin? Exp. Dermatol. 11, 159–87. 10.1034/j.1600-0625.2002.00112.x

Cox, N., Young, B.E., Bowles, P., Fernandez, M., Marin, J., Rapacciuolo, G., Böhm, M., Brooks, T.M., Hedges, S.B., Hilton-Taylor, C., Hoffmann, M., Jenkins, R.K.B., Tognelli, M.F., Alexander, G.J., Allison, A., Ananjeva, N.B., Auliya, M., Avila, L.J., Chapple, D.G., Cisneros-Heredia, D.F., Cogger, H.G., Colli, G.R., de Silva, A., Eisemberg, C.C., Els, J., Fong G, A., Grant, T.D., Hitchmough, R.A., Iskandar, D.T., Kidera, N., Martins, M., Meiri, S., Mitchell, N.J., Molur, S., Nogueira, C. de C., Ortiz, J.C., Penner, J., Rhodin, A.G.J., Rivas, G.A., Rödel, M.O., Roll, U., Sanders, K.L., Santos-Barrera, G., Shea, G.M., Spawls, S., Stuart, B.L., Tolley, K.A., Trape, J.F., Vidal, M.A., Wagner, P., Wallace, B.P., Xie, Y., 2022. A global reptile assessment highlights shared conservation needs of tetrapods. Nature 605, 285–290. 10.1038/s41586-022-04664-7

Donohue, M.E., Rowe, A.K., Kowalewski, E., Hert, Z.L., Karrick, C.E., Randriamanandaza, L.J., Zakamanana, F., Nomenjanahary, S., Andriamalala, R.Y., Everson, K.M., Law, A.D., Moe, L., Wright, P.C., Weisrock, D.W., 2022. Significant effects of host dietary guild and phylogeny in wild lemur gut microbiomes. ISME Communications 2, 33. 10.1038/s43705-022-00115-6

Douglas, G.M., Maffei, V.J., Zaneveld, J.R., Yurgel, S.N., Brown, J.R., Taylor, C.M., Huttenhower, C., Langille, M.G.I., 2020. PICRUSt2 for prediction of metagenome functions. Nat. Biotechnol. 38, 685–688. 10.1038/s41587-020-0548-6

Fontaine, S.S., Kohl, K.D., 2023. Ectotherm heat tolerance and the microbiome: current understanding, future directions and potential applications. Journal of Experimental Biology 226, jeb245761. 10.1242/jeb.245761

Gibbons, J.W., Scott, D.E., Ryan, T.J., Buhlmann, K.A., Tuberville, T.D., Metts, B.S., Greene, J.L., Mills, T., Leiden, Y., Poppy, S., Winne, C.T., Gibbons, J.W., 2000. The global decline of reptiles, déjà vu amphibians. Bioscience 50, 653–666. 10.1641/0006-3568(2000)050[0653:TGDORD]2.0.CO;2

Goolsby, E.W., 2016. Likelihood-based parameter estimation for high-dimensional phylogenetic comparative models: Overcoming the limitations of “distance-based” methods. Syst. Biol. 65, 852–870. 10.1093/sysbio/syw051

Grossi, C.E.M., Ulloa, R.M., Sahin, N., Tani, A., 2025. Methylobacterium as a key symbiont in plant-microbe interactions: Its ecological and agricultural significance. Plant Biotechnol. (Tokyo) 42, 229–241. 10.5511/plantbiotechnology.25.0309a

Harris, R.N., Brucker, R.M., Walke, J.B., Becker, M.H., Schwantes, C.R., Flaherty, D.C., Lam, B.A., Woodhams, D.C., Briggs, C.J., Vredenburg, V.T., Minbiole, K.P.C., 2009. Skin microbes on frogs prevent morbidity and mortality caused by a lethal skin fungus. ISME J. 3, 818–824. 10.1038/ismej.2009.27

Haydt, N.T., Neuman-Lee, L.A., 2026. Methods for examining immune and skin microbiome associations with dermatomycoses in reptiles: a review. Frontiers in Amphibian and Reptile Science. 10.3389/famrs.2026.1812456

Hill, A.J., Leys, J.E., Bryan, D., Erdman, F.M., Malone, K.S., Russell, G.N., Applegate, R.D., Fenton, H., Niedringhaus, K., Miller, A.N., Allender, M.C., Walker, D.M., 2018. Common cutaneous bacteria isolated from snakes inhibit growth of *Ophidiomyces ophiodiicola*. Ecohealth 15, 109–120. 10.1007/s10393-017-1289-y

Hoffbeck, C., Taylor, M.W., 2026. The microbiome in reptile health, disease, and ecology. Microbiology and Molecular Biology Reviews 90. 10.1128/mmbr.00128-25

Jiménez, R.R., Alvarado, G., Sandoval, J., Sommer, S., 2020. Habitat disturbance influences the skin microbiome of a rediscovered neotropical-montane frog. BMC Microbiol. 20, 292. 10.1186/s12866-020-01979-1

Kanehisa, M., Furumichi, M., Sato, Y., Matsuura, Y., Ishiguro-Watanabe, M., 2025. KEGG: biological systems database as a model of the real world. Nucleic Acids Res. 53, D672– D677. 10.1093/nar/gkae909

Li, X., Cheung, G.S., Watson, G.S., Watson, J.A., Lin, S., Schwarzkopf, L., Green, D.W., 2016. The nanotipped hairs of gecko skin and biotemplated replicas impair and/or kill pathogenic bacteria with high efficiency. Nanoscale 8, 18860–18869. 10.1039/C6NR05046H

Lin, H., Peddada, S. Das, 2020. Analysis of compositions of microbiomes with bias correction. Nat. Commun. 11, 3514. 10.1038/s41467-020-17041-7

Lowrey, L., Woodhams, D.C., Tacchi, L., Salinas, I., 2015. Topographical mapping of the Rainbow Trout (*Oncorhynchus mykiss*) microbiome reveals a diverse bacterial community with antifungal properties in the skin. Appl. Environ. Microbiol. 81, 6915–25. 10.1128/AEM.01826-15

Loyau, A., Bouchali, R., Sentenac, H., Schmeller, D.S., 2024. The commensal skin microbiome of amphibian mountain populations and its association with the pathogen *Batrachochytrium dendrobatidis*. Environ. Microbiol. 26, e16699. 10.1111/1462-2920.16699

MacArthur, R.H.., Wilson, E.O., 1969. The theory of island biogeography. Princeton University Press.

Mallick, H., Rahnavard, A., McIver, L.J., Ma, S., Zhang, Y., Nguyen, L.H., Tickle, T.L., Weingart, G., Ren, B., Schwager, E.H., Chatterjee, S., Thompson, K.N., Wilkinson, J.E., Subramanian, A., Lu, Y., Waldron, L., Paulson, J.N., Franzosa, E.A., Bravo, H.C., Huttenhower, C., 2021. Multivariable association discovery in population-scale meta-omics studies. PLoS Comput. Biol. 17, e1009442. 10.1371/journal.pcbi.1009442

Mazel, F., Davis, K.M., Loudon, A., Kwong, W.K., Groussin, M., Parfrey, L.W., 2018. Is host filtering the main driver of phylosymbiosis across the tree of life? mSystems 3, 10.1128/msystems.00097-18. 10.1128/msystems.00097-18

Meiri, S., 2024. SquamBase—A database of squamate (Reptilia: Squamata) traits. Global Ecology and Biogeography 33. 10.1111/geb.13812

Michalska-Madej, J., Janik-Superson, K., Zając, B., Krupiński, M., Smith, C., Seweryn, M., Ibáñez, A., 2026. Universes within universes: microbiome diversity associated with different body parts of the sand lizard (Lacerta agilis). PeerJ 14, 1–26. 10.7717/peerj.21061

Neely, W.J., Martins, R.A., Mendonça da Silva, C.M., Ferreira da Silva, T., Fleck, L.E., Whetstone, R.D., Woodhams, D.C., Cook, W.H., Prist, P.R., Valiati, V.H., Greenspan, S.E., Tozetti, A.M., Earley, R.L., Becker, C.G., 2023. Linking microbiome and stress hormone responses in wild tropical treefrogs across continuous and fragmented forests. Commun. Biol. 6, 1261. 10.1038/s42003-023-05600-9

Oksanen, J., Simpson, G.L., Blanchet, F.G., Kindt, R., Legendre, P., Minchin, P.R., O’Hara, R.B., Solymos, P., Stevens, M.H.H., Szoecs, E., Wagner, H., Barbour, M., Bedward, M., Bolker, B., Borcard, D., Borman, T., Carvalho, G., Chirico, M., De Caceres, M., Durand, S., Evangelista, H.B.A., FitzJohn, R., Friendly, M., Furneaux, B., Hannigan, G., Hill, M.O., Lahti, L., Martino, C., McGlinn, D., Ouellette, M.-H., Ribeiro Cunha, E., Smith, T., Stier, A., Ter Braak, C.J.F., Weedon, J., 2025. vegan: Community Ecology Package. 10.32614/CRAN.package.vegan

Paré, J.A., Sigler, L., 2016. An overview of reptile fungal pathogens in the genera *Nannizziopsis*, Paranannizziopsis, and Ophidiomyces. J. Herpetol. Med. Surg. 26, 46–53. 10.5818/1529-9651-26.1-2.46

Proksch, E., Brandner, J.M., Jensen, J., 2008. The skin: an indispensable barrier. Exp. Dermatol. 17, 1063–1072. 10.1111/j.1600-0625.2008.00786.x

Ramírez-Barahona, S., González-Serrano, F.M., Martínez-Ugalde, E., Soto-Pozos, A., Parra-Olea, G., Rebollar, E.A., 2023. Host phylogeny and environment shape the diversity of salamander skin bacterial communities. Anim. Microbiome 5, 52. 10.1186/s42523-023-00271-7

Revell, L.J., 2024. phytools 2.0: an updated R ecosystem for phylogenetic comparative methods (and other things). PeerJ 12, e16505. 10.7717/peerj.16505

Robak, M.J., Saenz, V., de Cortie, E., Richards-Zawacki, C.L., 2023. Effects of temperature on the interaction between amphibian skin bacteria and *Batrachochytrium dendrobatidis*. Front. Microbiol. 14. 10.3389/fmicb.2023.1253482

Ross, A.A., Rodrigues Hoffmann, A., Neufeld, J.D., 2019. The skin microbiome of vertebrates. Microbiome 7, 79. 10.1186/s40168-019-0694-6

Schilliger, L., Paillusseau, C., François, C., Bonwitt, J., 2023. Major emerging fungal diseases of reptiles and amphibians. Pathogens 12, 429. 10.3390/pathogens12030429

Sun, D., Herath, J., Zhou, S., Ellepola, G., Meegaskumbura, M., 2023. Associations of *Batrachochytrium dendrobatidis* with skin bacteria and fungi on Asian amphibian hosts. ISME Communications 3. 10.1038/s43705-023-00332-7

Trevelline, B.K., Fontaine, S.S., Hartup, B.K., Kohl, K.D., 2019. Conservation biology needs a microbial renaissance: A call for the consideration of host-associated microbiota in wildlife management practices. Proceedings of the Royal Society B: Biological Sciences 286, 20182448. 10.1098/rspb.2018.2448

Uetz, P., Freed, P., Aguilar, R., Reyes, F., Kudera, J., Hošek, J., 2026. The Reptile Database [WWW Document]. http://www.reptile-database.org.

van Hoek, M.L., 2014. Antimicrobial peptides in reptiles. Pharmaceuticals 7, 723–753. 10.3390/ph7060723

Varga, J.F.A., Bui-Marinos, M.P., Katzenback, B.A., 2019. Frog skin innate immune defences: Sensing and surviving pathogens. Front. Immunol. 9. 10.3389/fimmu.2018.03128

Walker, D.M., Leys, J.E., Grisnik, M., Grajal-Puche, A., Murray, C.M., Allender, M.C., 2019. Variability in snake skin microbial assemblages across spatial scales and disease states. ISME Journal 13, 2209–2222. 10.1038/s41396-019-0416-x

Watson, G.S., Green, D.W., Schwarzkopf, L., Li, X., Cribb, B.W., Myhra, S., Watson, J.A., 2015. A gecko skin micro/nano structure -A low adhesion, superhydrophobic, anti-wetting, self-cleaning, biocompatible, antibacterial surface. Acta Biomater. 21, 109–122. 10.1016/j.actbio.2015.03.007

Weitzman, C.L., Day, K., Gibb, K., Brown, G.P., Rachmansah, A., Christian, K., 2025. Unravelling Intrinsic and Extrinsic Factors Shaping the Rich Communities on Lizard Skin. Environ. Microbiol. Rep. 17. 10.1111/1758-2229.70172

Weitzman, C.L., Gibb, K., Christian, K., 2018. Skin bacterial diversity is higher on lizards than sympatric frogs in tropical Australia. PeerJ 2018, e5960. 10.7717/peerj.5960

Wickham, H., 2016. ggplot2: Elegant graphics for data analysis (2nd ed.).

Williams, C.E., Lopez Tacoaman, Y.F., Fontaine, S.S., Logan, M.L., 2026. The lizard microbiome: patterns, drivers, and functional implications. FEMS Microbiol. Lett. 10.1093/femsle/fnag049

Williams, C.L., Caraballo-Rodríguez, A.M., Allaband, C., Zarrinpar, A., Knight, R., Gauglitz, J.M., 2019. Wildlife-microbiome interactions and disease: Exploring opportunities for disease mitigation across ecological scales. Drug Discov. Today Dis. Models 28, 105–115. 10.1016/j.ddmod.2019.08.012

Woodhams, D.C., McCartney, J., Walke, J.B., Whetstone, R., 2023. The adaptive microbiome hypothesis and immune interactions in amphibian mucus. Dev. Comp. Immunol. 145. 10.1016/j.dci.2023.104690

Yenmiş, M., Ayaz, D., 2023. The story of the finest armor: Developmental aspects of reptile skin. J. Dev. Biol. 11. 10.3390/jdb11010005

Zani, P.A., Vitt, L.J., 1995. Techniques for capturing arboreal lizards. Herpetol. Rev. 26, 136– 137.

Zanovello, L., Galla, G., Girardi, M., Casari, S., Lo Presti, I., Pedrini, P., Bertorelle, G., Hauffe, H.C., 2024. More than meets the eye: Unraveling the interactions between skin microbiota and habitat in an opportunistic amphibian. Microb. Ecol. 87, 176. 10.1007/s00248-025-02489-1

