## Supplementary Figures for "Skin microbiomes in Neotropical lizards reflect local habitat yet are distinct from the environment"

L. C. Cook. Department of Biological Sciences, Binghamton University, State University of New York, Binghamton, NY, 13902. Email: lcook@binghamton.edu

L. Swierk. Department of Biological Sciences, Binghamton University, State University of New York, Binghamton, NY, 13902. Phone: 607.777.4121. Email: lindseyns@gmail.com.

### Supplemental Figures

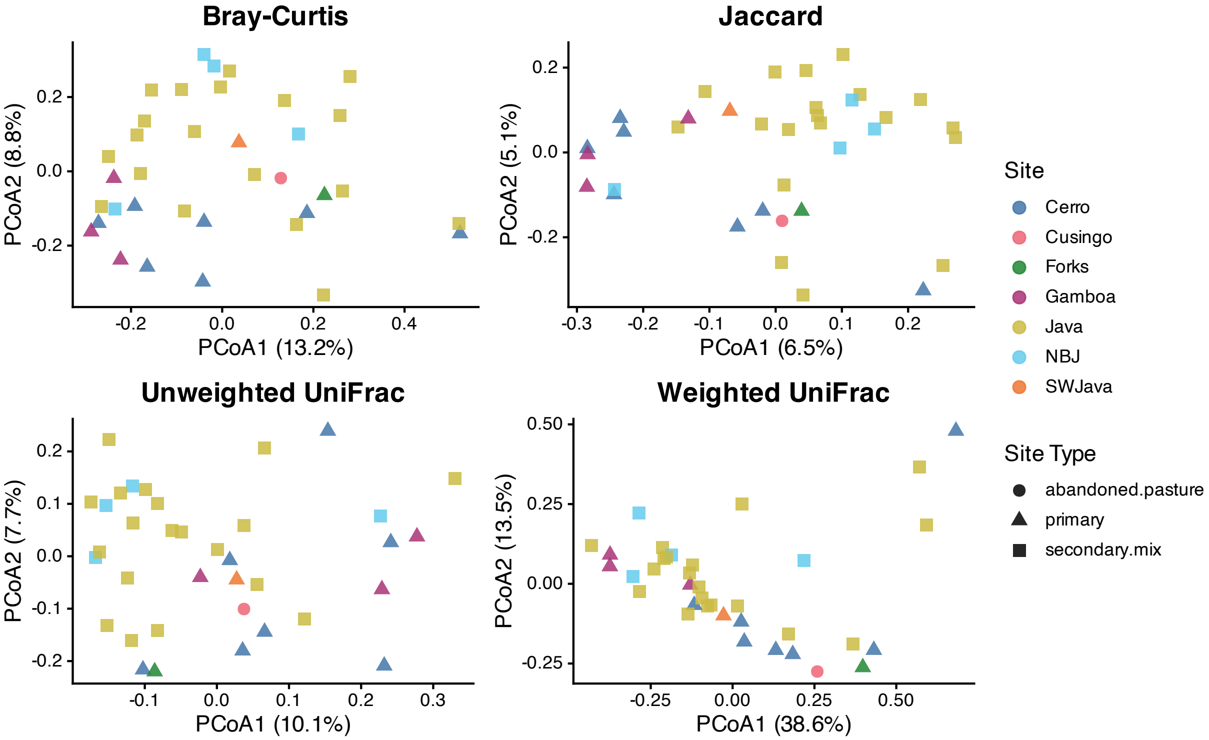



**Figure S1. Beta diversity of *Anolis aquaticus* skin microbiomes at Las Cruces across host variables before removing environmental ASVs.** Principal coordinates analysis (PCoA) of four beta diversity metrics. Each point represents an individual microbiome sample, with shapes indicating habitat type and colors indicating sampling sites.

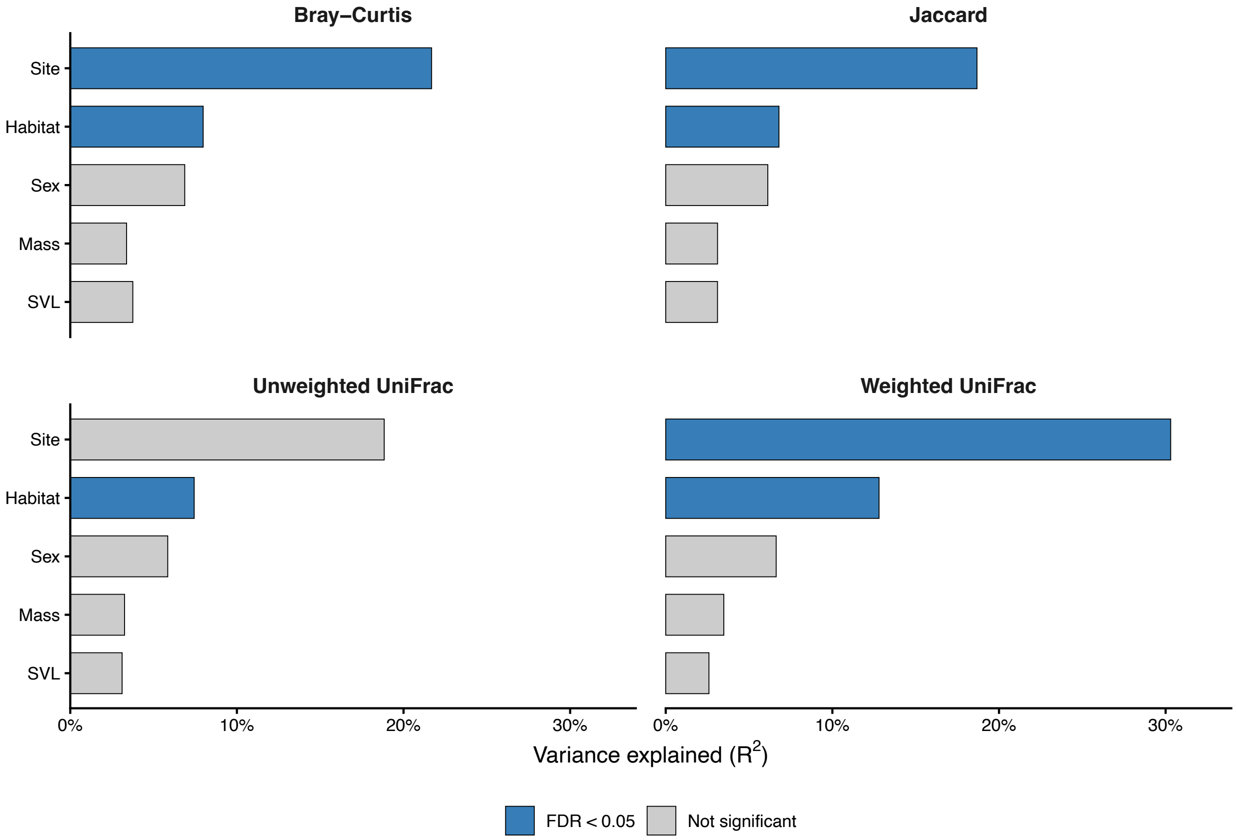


**Figure S2. Effects of host characteristics on *Anolis aquaticus* skin microbiome beta diversity at Las Cruces for each metric before filtering environmental ASVs.** Percentage of variation in microbial community composition explained using PERMANOVA.

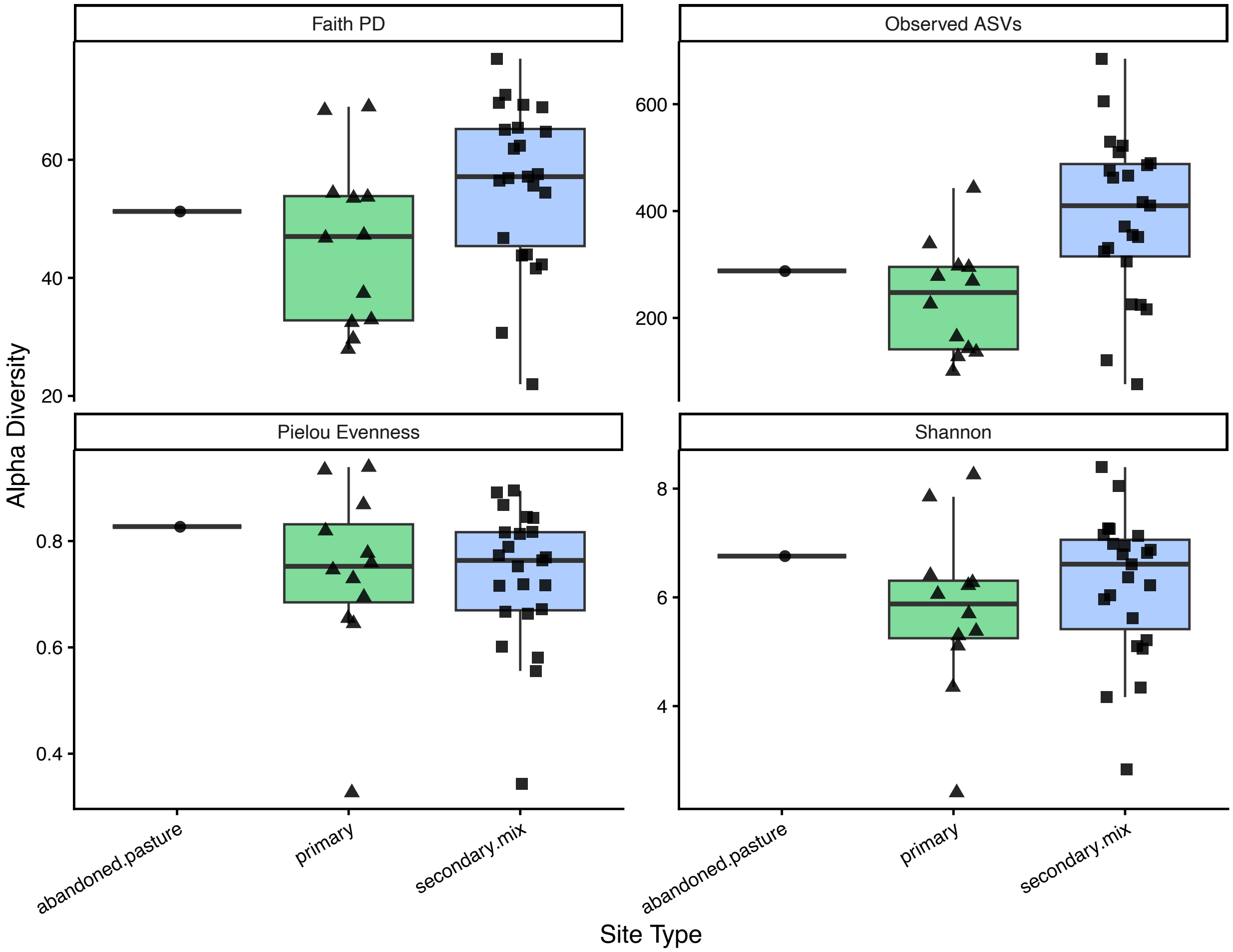


**Figure S3. Alpha diversity of *Anolis aquaticus* skin microbiomes at Las Cruces across habitat types before removing environmental ASVs.** Points represent individual samples, with shapes indicating habitat type. Boxes represent the interquartile range, horizontal lines indicate medians, and whiskers extend to 1.5 times the interquartile range. Wilcoxon rank-sum tests showed Observed ASV richness was significantly higher in secondary/mixed forest than in primary forest ($W = 54.5$, $p = 0.00392$, FDR = 0.0157). Faith PD also tended to be higher in secondary/mixed forest ($W = 79$, $p = 0.0421$), although this difference was not significant after FDR correction (FDR = 0.0841). No significant differences were detected in Pielou's evenness (FDR = 0.821) or Shannon diversity (FDR = 0.452). The abandoned pasture sample was retained in visualizations but excluded from statistical comparisons due to insufficient replication

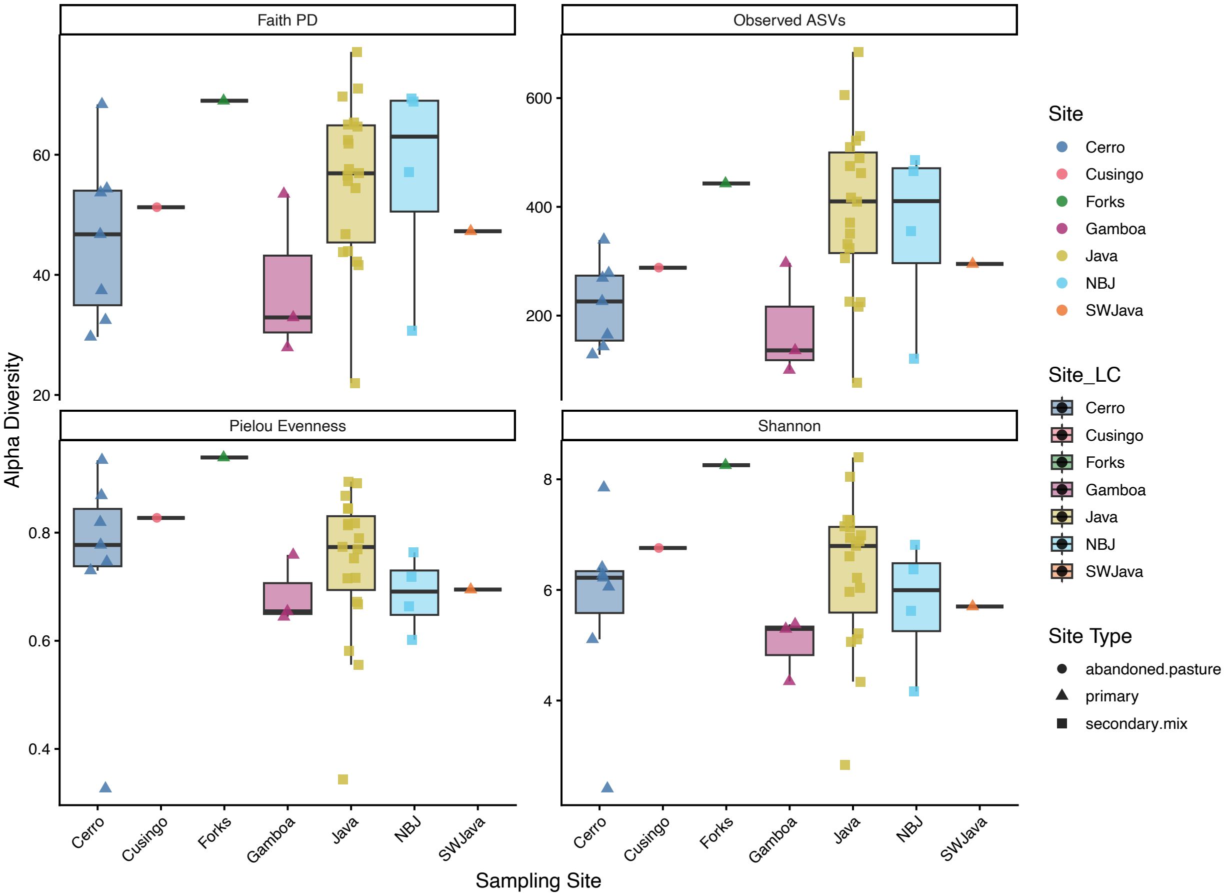



**Figure S4. Alpha diversity of *Anolis aquaticus* skin microbiomes at Las Cruces across sampling sites and habitat types before filtering.** Points represent individual samples with colors indicating sampling site and shapes indicating habitat type. Boxes represent the interquartile range, horizontal lines indicate medians, and whiskers extend to 1.5 times the interquartile range. Wilcoxon rank-sum tests found no significant pairwise differences among sampling sites for any alpha diversity metric (all adjusted p-values $> 0.05$).

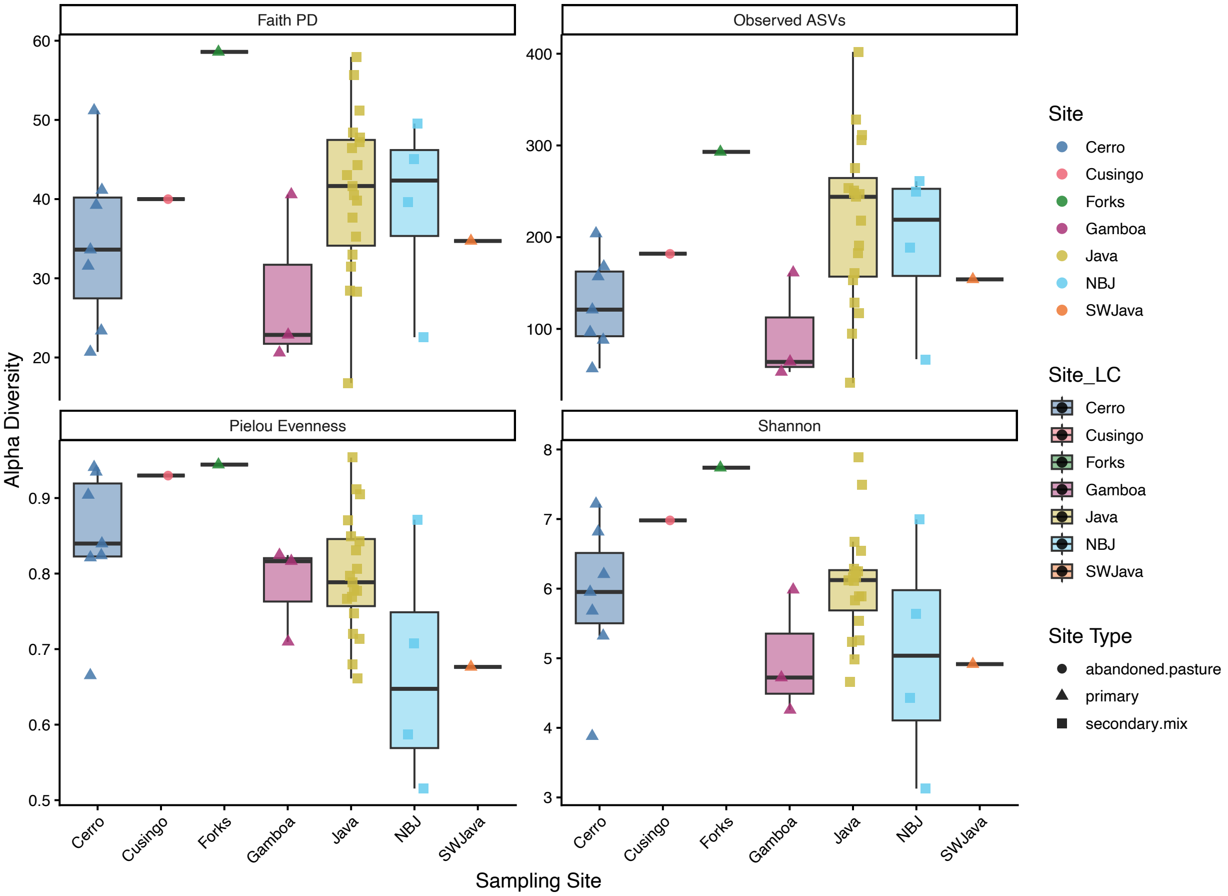



**Figure S5. Alpha diversity of *Anolis aquaticus* skin microbiomes at Las Cruces across sampling sites and habitat types after filtering environmental ASVs.** Points represent individual samples with colors indicating sampling site and shapes indicating habitat type. Boxes represent the interquartile range, horizontal lines indicate medians, and whiskers extend to 1.5 times the interquartile range. Wilcoxon rank-sum tests found no significant pairwise differences among sampling sites for any alpha diversity metric (all adjusted p-values $\geq 0.380$). Although observed ASV richness differed between Cerro and Java ($W = 26$, $p = 0.0181$) and between Gamboa and Java ($W = 7.5$, $p = 0.0498$) before multiple-testing correction, neither comparison remained significant after FDR correction (FDR = 0.380 and 0.523, respectively).

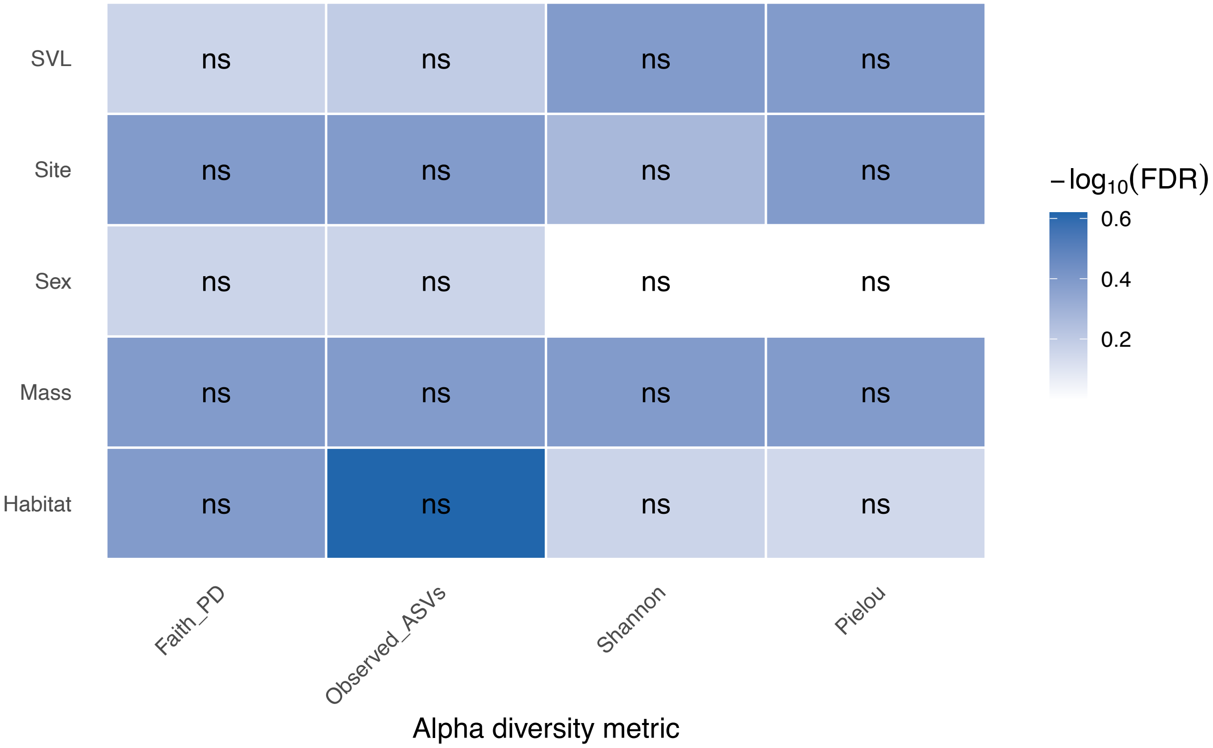


**Figure S6. Associations between host characteristics and alpha diversity in *Anolis aquaticus* at Las Cruces before filtering environmental ASVs.** Heatmap showing associations between host and environmental variables alpha-diversity metrics. Categorical variables were evaluated using Kruskal–Wallis tests, while continuous variables were assessed using Spearman rank correlations. Color intensity represents $-\log_{10}$-transformed FDR-adjusted P-values (Benjamini–Hochberg correction). No associations were statistically significant after multiple-testing correction (FDR $\geq$ 0.05; ns).

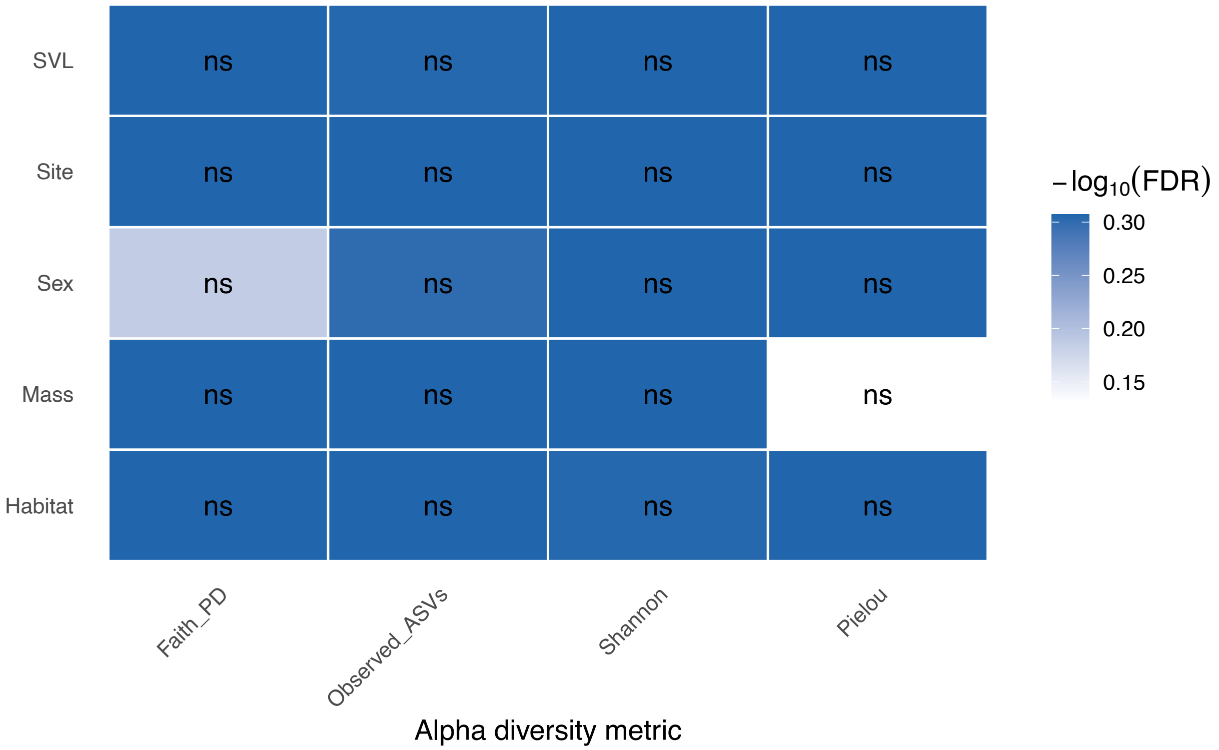


**Figure S7. Associations between host characteristics and alpha diversity in *Anolis aquaticus* at Las Cruces after filtering environmental ASVs.** Heatmap showing associations between host and environmental variables alpha-diversity metrics. Categorical variables were evaluated using Kruskal–Wallis tests, while continuous variables were assessed using Spearman rank correlations. Color intensity represents $-\log_{10}$-transformed FDR-adjusted P-values (Benjamini–Hochberg correction). No associations were statistically significant after multiple-testing correction (FDR $\geq$ 0.05; ns).

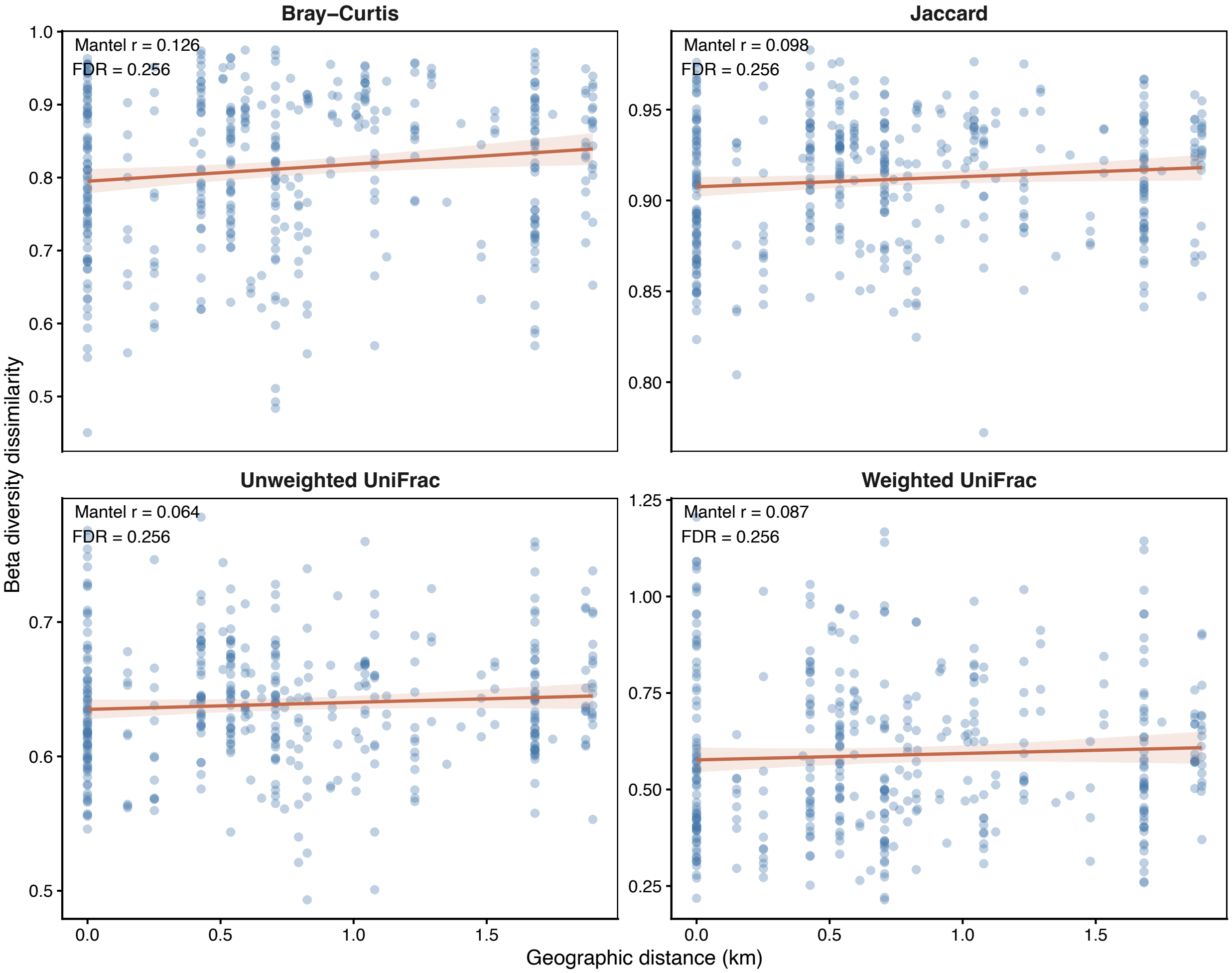


**Figure S8. Relationship between geographic distance and skin microbiome beta diversity in *Anolis aquaticus* at Las Cruces before filtering environmental ASVs.** Pairwise geographic distances (km) were compared with microbiome dissimilarity. Each point represents a pairwise comparison between individual lizards. Orange lines indicate fitted linear regressions with 95% confidence intervals. Spearman Mantel tests (9,999 permutations) revealed weak, nonsignificant positive correlations across all four metrics (Mantel $r = 0.064$–$0.126$; FDR = 0.256).

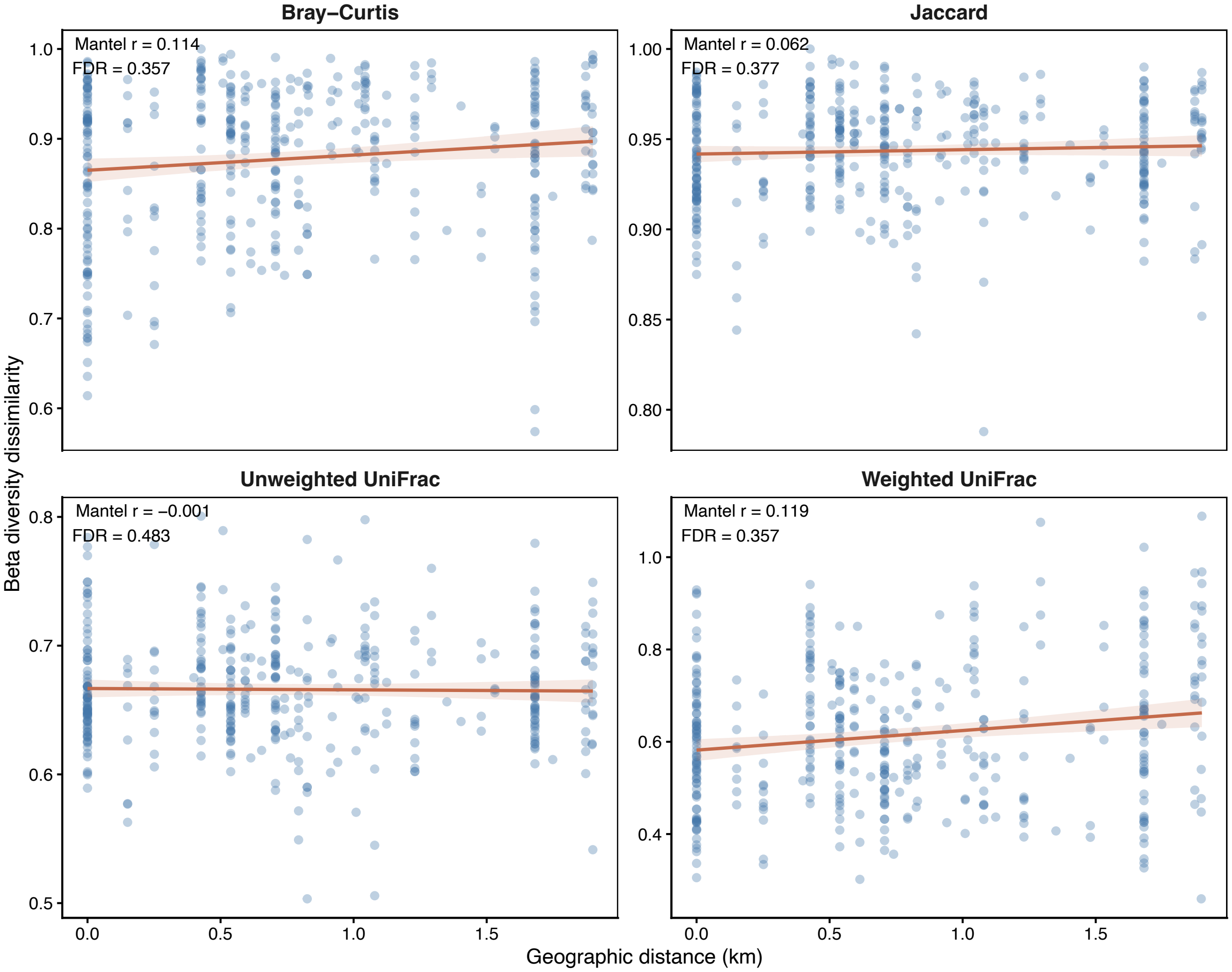


**Figure S9. Relationship between geographic distance and skin microbiome beta diversity in *Anolis aquaticus* at Las Cruces after filtering environmental ASVs.** Pairwise geographic distances (km) were compared with microbiome dissimilarity. Each point represents a pairwise comparison between individual lizards. Orange lines indicate fitted linear regressions with 95% confidence intervals. Spearman Mantel tests (9,999 permutations) revealed weak or negligible correlations across all four metrics (Mantel $r$ = -0.001 to 0.119), none of which were statistically significant after Benjamini–Hochberg correction (FDR = 0.357–0.483).
